# VE-cadherin and N-cadherin partition stability and plasticity at endothelial cell-cell junctions

**DOI:** 10.64898/2026.12.15.773869

**Authors:** Qiyao Lin, Reuben Samson, Chen-Yang Su, Shailaja Seetharaman, Anne-Claude Gingras, Arnold Hayer

## Abstract

Endothelial cells co-express two classical cadherins, VE-cadherin and N-cadherin, but why both are needed remains unclear. Here we show that the two cadherins support complementary, partially segregated junctional states in human endothelial cells. VE-cadherin forms clustered, persistent junctions that coordinate collective migration and promote junctional accumulation of VASP, whose loss disrupts local actin organization and weakens monolayer resistance to contractile challenges. By contrast, junctional N-cadherin turns over rapidly, promotes cell-autonomous protrusions associated with Rac activity and, when over-expressed, increases permeability. Exchanging the juxtamembrane domain shifts VE-cadherin towards N-cadherin-like behaviour, whereas the reciprocal swap does not confer VE-cadherin-like properties. Proximity labelling further reveals distinct cadherin-biased molecular neighbourhoods. The balance between VE-cadherin and N-cadherin is mechanically tunable: disturbed flow increases N-cadherin and reduces VE-cadherin and VASP transcripts, and acute contractility preferentially enriches junctional N-cadherin. We propose that a cadherin rheostat links junctional stability, cellular plasticity and barrier function.

## INTRODUCTION

The vascular endothelium forms a critical barrier regulating the exchange between blood vessels and surrounding tissues. This barrier function relies on cell–cell adhesion, primarily mediated by adherens junctions (AJs), where cadherins, transmembrane adhesion receptors, connect the actin cytoskeletons of adjacent cells through their association with intracellular catenin proteins^1,2^. A unique feature of endothelial cells is their co-expression of two classical cadherins: vascular endothelial (VE)-cadherin and neural (N)-cadherin, raising intriguing questions about their respective roles in endothelial function^3^.

Genetic studies in mice have established that both cadherins are essential for vascular development. Deletion of either VE-cadherin or N-cadherin leads to embryonic lethality due to severe vascular defects^4–6^. However, their individual contributions to endothelial function appear distinct. VE-cadherin, expressed exclusively in endothelial cells, is the primary determinant of barrier function, as evidenced by increased vascular permeability upon its disruption^7^. In contrast, N-cadherin, which is also expressed in neural and mesenchymal cell types, has been implicated in endothelial-mural cell interactions^8^, though its precise role in endothelial cell–cell adhesion remains controversial^3,4,9^.

This controversy stems from conflicting reports about the subcellular distribution and functional hierarchy of these cadherins. An early study reported that VE-cadherin preferentially localized to endothelial cell–cell junctions, whereas N-cadherin was more diffusely distributed across the membrane^3^. By contrast, later work demonstrated that N-cadherin also localizes to endothelial cell–cell junctions in addition to its diffuse membrane pool^4^. These studies also led to different models of their functional hierarchy: VE-cadherin was proposed to restrict N-cadherin junctional localization^3^, whereas N-cadherin was subsequently placed upstream of VE-cadherin by regulating its expression^4^.

These contradictions may be explained in part by the mechanical behaviour of AJs, which are dynamic, mechanosensitive complexes that sense and transmit force rather than simply holding cells together^10–12^. This property is particularly relevant in the endothelium, where cells experience hemodynamic forces^13^. While direct measurements have confirmed that VE-cadherin forms significantly stronger bonds than N-cadherin under force^14^, how this fundamental difference translates to distinct contributions to overall junctional mechanotransduction remains a key area of investigation. Critically, the dynamic regulation of the actin cytoskeleton at AJs is essential for their stability and function and involves the interplay of various actin-binding proteins, including those that promote actin polymerization^15^. One such protein, vasodilator-stimulated phosphoprotein (VASP), localizes to endothelial AJs and plays a crucial role in regulating actin dynamics^16^. VASP promotes actin filament elongation and bundling^17–19^, thereby influencing the mechanical properties of the cytoskeleton and mediating force transmission.

The mechanical sensitivity of AJs is highly relevant to vascular disease, especially atherosclerosis^13,20^. Atherosclerotic lesions preferentially develop at arterial branch points and curvatures exposed to disturbed flow, where endothelial cells experience low-magnitude, oscillatory and multidirectional shear stress rather than the stable unidirectional shear characteristic of athero-protected regions^20,21^. These altered hemodynamic conditions are associated with endothelial dysfunction and impaired barrier regulation^22^, but the molecular mechanisms linking hemodynamic forces to barrier disruption remain incompletely understood. Of particular interest is how these mechanical cues might differentially affect VE-cadherin and N-cadherin function, potentially contributing to pathological vascular remodelling.

Recent studies have highlighted complex interactions between mechanical forces, cadherin-based adhesion, and cytoskeletal organization in endothelial cells^11,13,22^. Changes in hemodynamic forces can alter both the expression and localization of junctional proteins, with important consequences for barrier function^22^. However, while the role of VE-cadherin in maintaining vascular integrity is well established, the potential contribution of N-cadherin to barrier regulation under pathological conditions remains unclear. Understanding how these two cadherins respond to and transduce mechanical signals could provide crucial insights into the mechanisms of endothelial dysfunction in vascular disease.

Here, we address these long-standing questions by demonstrating that VE-cadherin and N-cadherin establish functionally distinct adhesion complexes in endothelial cells, characterized by partial spatial segregation, different dynamics and mechanical responses. Through systematic domain analysis, we identify the juxtamembrane region as a crucial determinant of cadherin-specific properties. VASP accumulates at VE-cadherin-rich junctions and is required for local actin organization and mechanical stability, whereas N-cadherin promotes cellular dynamics through Rac signalling. Reciprocal proximity labelling links each cadherin to a different molecular environment. Finally, disturbed flow and acute contractility both shift the cadherin balance toward N-cadherin, with increased permeability as a consequence. Our results indicate that VE-cadherin and N-cadherin play complementary roles, allowing endothelial cells to maintain barrier integrity while remaining dynamic.

## RESULTS

### VE-cadherin and N-cadherin occupy overlapping and segregated domains at endothelial cell–cell junctions

Resolving the functional relationship between VE-cadherin and N-cadherin first requires defining how the two cadherins are organized within the same endothelial junctional interface. We therefore examined the endogenous localization of both cadherins in HT-HUVEC (hTERT-immortalized human umbilical vein endothelial cells^23^) monolayers by immunofluorescence. Both proteins were detected at cell–cell contacts, supporting the presence of junctional pools of both cadherins. However, their distributions were only partially overlapping: VE-cadherin was concentrated in discrete, finger-like junctional structures, whereas N-cadherin occupied a broader junctional region surrounding and extending beyond VE-cadherin-enriched domains (Fig. 1a). Line-scan analysis across multiple junctions confirmed this distinction, with VE-cadherin showing a sharper peak at cadherin finger tips and N-cadherin extending over a wider spatial range across the junctional interface (Fig. 1b,c).

**Figure 1.**
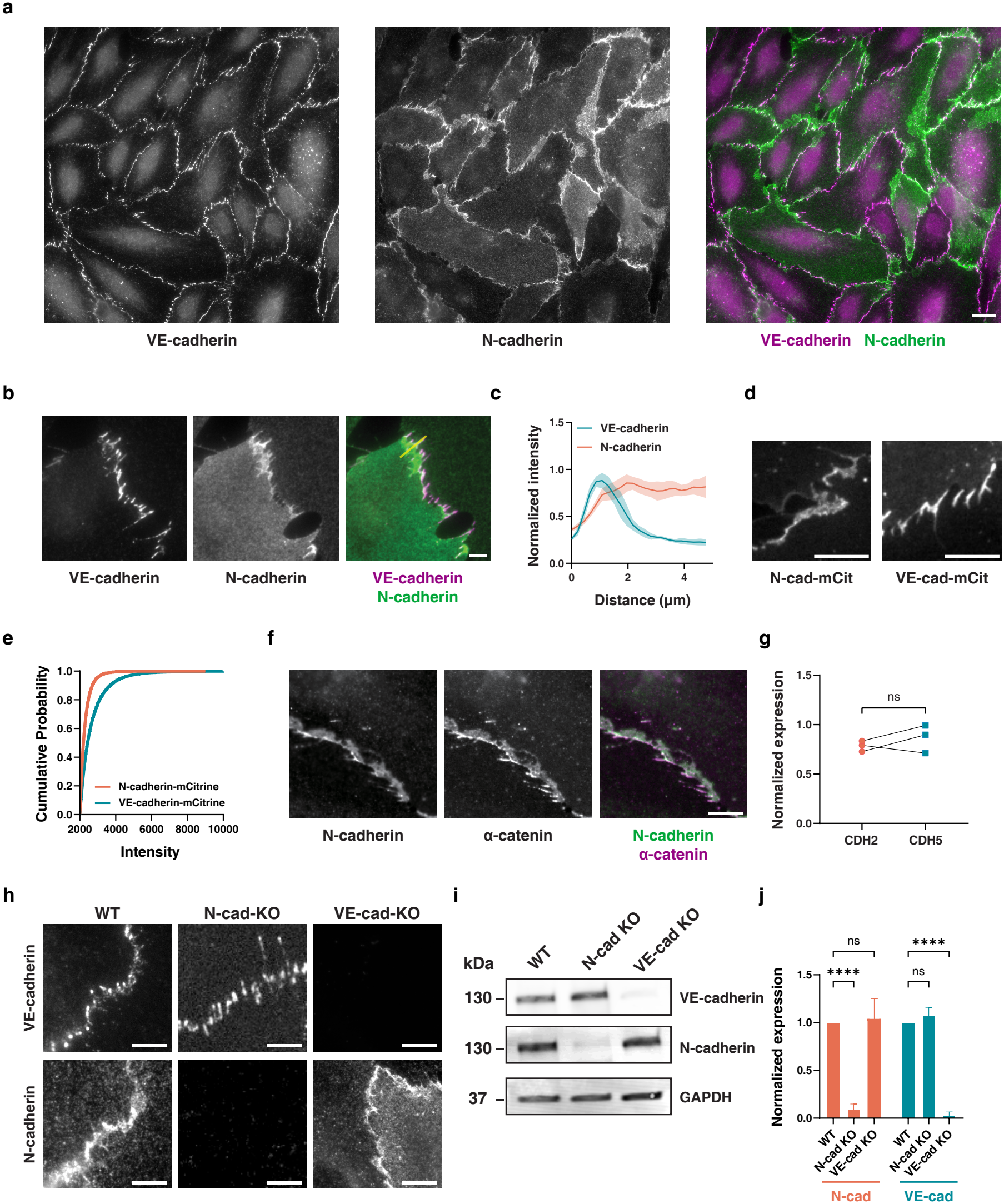
VE-cadherin and N-cadherin occupy overlapping and segregated domains at endothelial cell–cell junctions. **a**, Representative immunofluorescence images of endogenous VE-cadherin and N-cadherin in confluent HT-HUVEC. Scale bar, 20 μm. **b**, Representative junctional section as used for across-junction intensity analysis in **c**. Scale bar, 5 μm. The yellow line indicates one example of a line-scan. **c**, Normalized fluorescence intensity profiles of VE-cadherin and N-cadherin across cell-cell junctions. For each scan, the junction centre was manually defined from the corresponding image. Each profile was normalized to its own maximum intensity before averaging; profiles were not min-max normalized or symmetrized. The curves therefore represent relative spatial distributions rather than absolute fluorescence intensities. Data are shown as mean ± s.d. from 12 profiles across three independent experiments. **d**, Representative images of cell-cell junctions in HT-HUVEC stably expressing VE-cadherin-mCitrine or N-cadherin-mCitrine. Scale bars, 10 μm. **e**, Cumulative probability distributions of background-subtracted junctional fluorescence intensities for VE-cadherin-mCitrine and N-cadherin-mCitrine. Junctional regions were defined using ilastik-generated masks. Data were pooled from 12 junctions across three independent experiments. **f**, Representative immunofluorescence images of endogenous N-cadherin and α-catenin, consistent with junctional N-cadherin incorporating into the canonical cadherin-catenin complex. Scale bar, 10 μm. **g**, qPCR analysis of CDH2 (encoding N-cadherin) and CDH5 (encoding VE-cadherin) mRNA levels in HT-HUVEC after normalization to GAPDH. Each data point represents the mean of technical triplicates from three independent experiments. ns, not significant; paired t-test. **h**, Representative immunofluorescence images of VE-cadherin and N-cadherin in wild-type, N-cadherin knockout (N-cad-KO) and VE-cadherin knockout (VE-cad-KO) HT-HUVEC, showing junctional organization of the remaining cadherin. Scale bars, 10 μm. **i**, Representative western blot analysis of VE-cadherin and N-cadherin protein levels in wild-type, N-cad-KO, and VE-cad-KO HT-HUVEC. GAPDH was used as a loading control. **j**, Quantification of western blots in i. Cadherin signals were normalized to GAPDH and then to the corresponding wild-type level. Data are shown as mean ± s.d. from three independent experiments. ****P < 0.0001; ns, not significant; one-way ANOVA with Dunnett’s multiple-comparisons test.

To test whether this difference reflected cadherin-specific organization rather than antibody-dependent detection, we analysed HT-HUVEC stably expressing either VE-cadherin–mCitrine or N-cadherin–mCitrine. These reporters reproduced the endogenous patterns: VE-cadherin–mCitrine formed sharper, higher-intensity junctional structures, whereas N-cadherin-mCitrine was distributed more broadly along cell-cell contacts (Fig. 1d). Consistently, cumulative intensity analysis showed an enrichment of VE-cadherin-mCitrine in the high-intensity fraction, indicating a greater tendency of VE-cadherin to assemble into dense junctional clusters (Fig. 1e). Co-expression of VE-cadherin-mCitrine and N-cadherin-mRuby3 in the same HT-HUVEC monolayers further supported this partial spatial segregation (Extended Data Fig. 1a). In addition, exogenous VE-cadherin-mCitrine expression in MCF10A human breast epithelial cells resulted in finger-like junctional structures resembling those observed in HT-HUVEC, suggesting that this morphology is at least partly linked to VE-cadherin itself (Extended Data Fig. 1b).

We next asked whether the broader N-cadherin distribution nevertheless represented a bona fide junctional pool. Endogenous N-cadherin colocalized with α-catenin at endothelial cell-cell contacts, placing N-cadherin within regions containing the core cadherin-catenin adhesion machinery (Fig. 1f). Thus, although N-cadherin is less sharply clustered than VE-cadherin, it is associated with a canonical AJ component.

Finally, we asked whether the distinct junctional organization of VE-cadherin and N-cadherin required reciprocal maintenance between the two cadherins. qPCR analysis first confirmed that both CDH2 and CDH5 transcripts, encoding N-cadherin and VE-cadherin, respectively, were readily detected in HT-HUVEC, at comparable levels after normalization to GAPDH (Fig. 1g). We then perturbed each cadherin individually using CRISPR-Cas9-mediated knockout. Loss of one cadherin did not abolish the characteristic junctional morphology of the other. VE-cadherin retained its finger-like organization in N-cadherin-knockout (N-cad-KO) cells, whereas N-cadherin remained broadly distributed at cell-cell contacts in VE-cadherin-knockout (VE-cad-KO) cells (Fig. 1h). Western blotting further showed that knockout of either cadherin did not detectably alter the total protein abundance of the other (Fig. 1i,j). Thus, the distinct spatial organization of VE-cadherin and N-cadherin does not require the presence of the other cadherin under these conditions.

### VE-cadherin and N-cadherin mediate divergent functional properties at endothelial cell-cell junctions

The coexistence, partial segregation, and differential clustering of VE-cadherin and N-cadherin prompted us to investigate whether these architectures translate into different endothelial behaviours. In monolayers of HT-HUVEC, cells migrate spontaneously, displaying patterns of locally coordinated movement, which requires mechanical coupling across cell-cell junctions^23^. To quantify this behaviour, we used automated tracking of Hoechst-labelled nuclei to measure migration speed and collective coordination, with coordination calculated as the mean pairwise correlation of velocity vectors between each tracked cell and neighbouring cells within a 100-μm radius, averaged across the monolayer, as described previously^23^. We first quantified collective migration in HT-HUVEC monolayers in which either cadherin was stably overexpressed or deleted by CRISPR-Cas9. Loss of either VE-cadherin or N-cadherin reduced migration speed, indicating that efficient monolayer movement requires both cadherin systems (Fig. 2a). N-cadherin overexpression in otherwise wildtype (WT) HT-HUVEC had the opposite effect and increased migration speed (Fig. 2a). Coordination analysis showed that this faster migratory state was less collectively organized, whereas loss of VE-cadherin caused the strongest reduction in coordination (Fig. 2b). Thus, endothelial collective migration depends on cadherin balance: loss of either cadherin compromises efficient movement, whereas increased N-cadherin shifts the monolayer toward a faster and less coordinated state, and VE-cadherin is particularly important for maintaining collective coherence.

**Figure 2.**
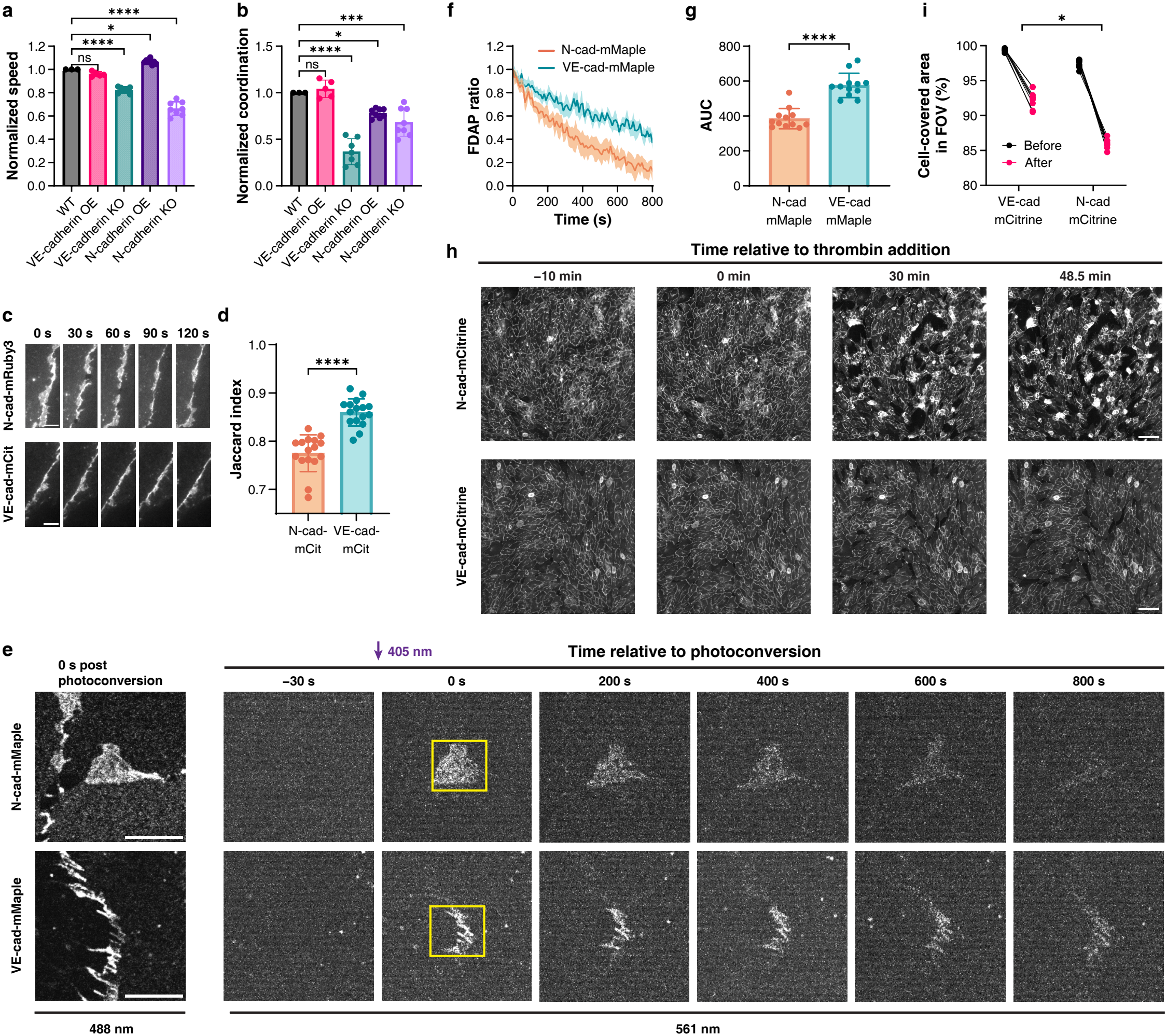
VE-cadherin and N-cadherin mediate divergent functional properties at endothelial cell-cell junctions. **a, b**, Quantification of normalized cell migration speed and coordination in HT-HUVEC, under the indicated cadherin perturbations: wild-type (WT), VE-cadherin overexpression (OE), VE-cad-KO, N-cadherin overexpression (OE) and N-cad-KO. Data are mean ± s.d.; n = 5-8 wells (≥400 cells each) from three independent experiments; one-way ANOVA with Dunnett’s multiple-comparisons test versus WT. **c**, Representative time-lapse series of N-cadherin-mRuby3 and VE-cadherin-mCitrine expressing HT-HUVEC. Scale bar, 5 μm. **d**, Quantification of junctional dynamics using the Jaccard index between junction masks in consecutive frames. Data are mean ± s.d.; n = 16 junctions from three independent experiments; unpaired t-test. **e**, Representative fluorescence decay after photoconversion (FDAP) time series of junctional N-cadherin-mMaple or VE-cadherin-mMaple. The 488-nm channel shows junctional localization post photoconversion; the 561-nm channel shows the photoconverted signal and its decay over time. Yellow boxes indicate 405-nm-photoconverted regions of interest (ROIs). Scale bars, 10 μm. **f**, FDAP ratio over time for N-cadherin-mMaple and VE-cadherin-mMaple after local photoconversion. Data are mean ± s.d.; n = 12 ROIs from 12 junctions across three independent experiments. **g**, Quantification of cadherin retention by area under the FDAP decay curve. Data are mean ± s.d.; n = 12 ROIs from 12 junctions across three independent experiments; unpaired t-test. **h**, Representative time-lapse image series of N-cadherin-mCitrine or VE-cadherin-mCitrine expressing HT-HUVEC, before and after addition of thrombin (1 U/ml) at 0 min. Scale bar, 100 μm. **i**, Quantification of cell-covered image area before and 50 min after thrombin addition. Lines connect measurements from the same field of view (FOV). Data comprise 11 FOVs for N-cadherin-mCitrine and 9 FOVs for VE-cadherin-mCitrine, collected across three independent experiments. Coverage loss was calculated for each FOV as pretreatment minus post-treatment coverage, expressed in percentage points, and averaged within each condition in each experiment. The bracket indicates the between-condition comparison of these experiment-level mean differences using a two-sided paired t-test, with conditions paired within each experiment (VE-cad 9 FOV and N-cad 11 FOV). For all panels, * P < 0.05, *** P < 0.001, **** P < 0.0001; ns, not significant.

We then examined whether these differences in collective behaviour were accompanied by differences in junctional dynamics and remodelling, a process driven at endothelial junctions by Rac and Arp2/3-dependent junction-associated intermittent lamellipodia (JAIL)^24,25^. Time-lapse imaging of cadherin-enriched junctions showed that N-cadherin-dominant junctions changed shape more rapidly over time, whereas VE-cadherin-dominant junctions (N-cadherin-mRuby3 and VE-cadherin-mCitrine overexpressed in otherwise WT HT-HUVEC, respectively) remained morphologically more persistent (Fig. 2c, Supplementary Video 1). To quantify this behaviour, we calculated the Jaccard index between junctional masks in consecutive frames, where higher values indicate greater frame-to-frame preservation of junctional structure. VE-cadherin-dominant junctions showed a higher Jaccard index than N-cadherin-dominant junctions, indicating that VE-cadherin-rich contacts are morphologically more stable over short time scales (Fig. 2d).

To determine whether this morphological stability reflected differences in cadherin turnover at junctions, we used fluorescence decay after photoconversion (FDAP, Materials and Methods) with mMaple-tagged cadherins. Junctional regions were identified in the green-state signal, locally photoconverted with 405 nm illumination to the red state, and the decay of the red-state signal was followed over time (Fig. 2e, Supplementary Video 2). N-cadherin-mMaple fluorescence decayed more rapidly than VE-cadherin-mMaple fluorescence after photoconversion (Fig. 2f). Quantification by area under the decay curve showed greater retention of VE-cadherin at junctions, indicating slower molecular turnover relative to N-cadherin (Fig. 2g).

Finally, we tested whether the two cadherins differed in their ability to maintain junctional integrity under mechanical stress. WT HT-HUVEC monolayers expressing either N-cadherin-mCitrine or VE-cadherin-mCitrine were challenged with thrombin to acutely increase actomyosin contractility, and cell-covered area was quantified as a readout of junction breakage and monolayer disruption. Following thrombin addition, N-cadherin-mCitrine monolayers showed greater loss of cell-covered area, whereas VE-cadherin-mCitrine monolayers better preserved monolayer coverage (Fig. 2h,i, Supplementary Video 3). Together, these results indicate that N-cadherin favours a more dynamic and motile endothelial state, whereas VE-cadherin supports coordinated collective behaviour, slower junctional turnover and greater resistance to contractility-induced mechanical disruption.

### The juxtamembrane domain contributes to cadherin-specific junctional architecture and behaviour

To identify cadherin regions that encode junctional behaviour, we generated VE/N-cadherin chimeras by exchanging selected domains between the two proteins (Fig. 3a). Live-cell imaging revealed that junctional architecture tracked with juxtamembrane-domain identity. Chimeras containing the VE-cadherin juxtamembrane domain formed finger-like, punctate junctions, whereas chimeras containing the N-cadherin juxtamembrane domain showed broader junctional morphologies (Fig. 3b). Quantitative skeleton-based analysis further resolved these differences (Extended Data Fig. 2). VE-cadherin and VE-N_TM_, in which the VE-cadherin transmembrane region was replaced by that of N-cadherin, occupied a feature space characterized by shorter and thinner junctional structures. By contrast, N-cadherin formed longer and thicker junctional structures, and VE-N_JMD_, in which the VE-cadherin juxtamembrane domain was replaced by that of N-cadherin, shifted away from the VE-cadherin distribution and towards that of N-cadherin (Fig. 3c). These findings identify the juxtamembrane domain as an important determinant of cadherin-specific junctional architecture.

**Figure 3.**
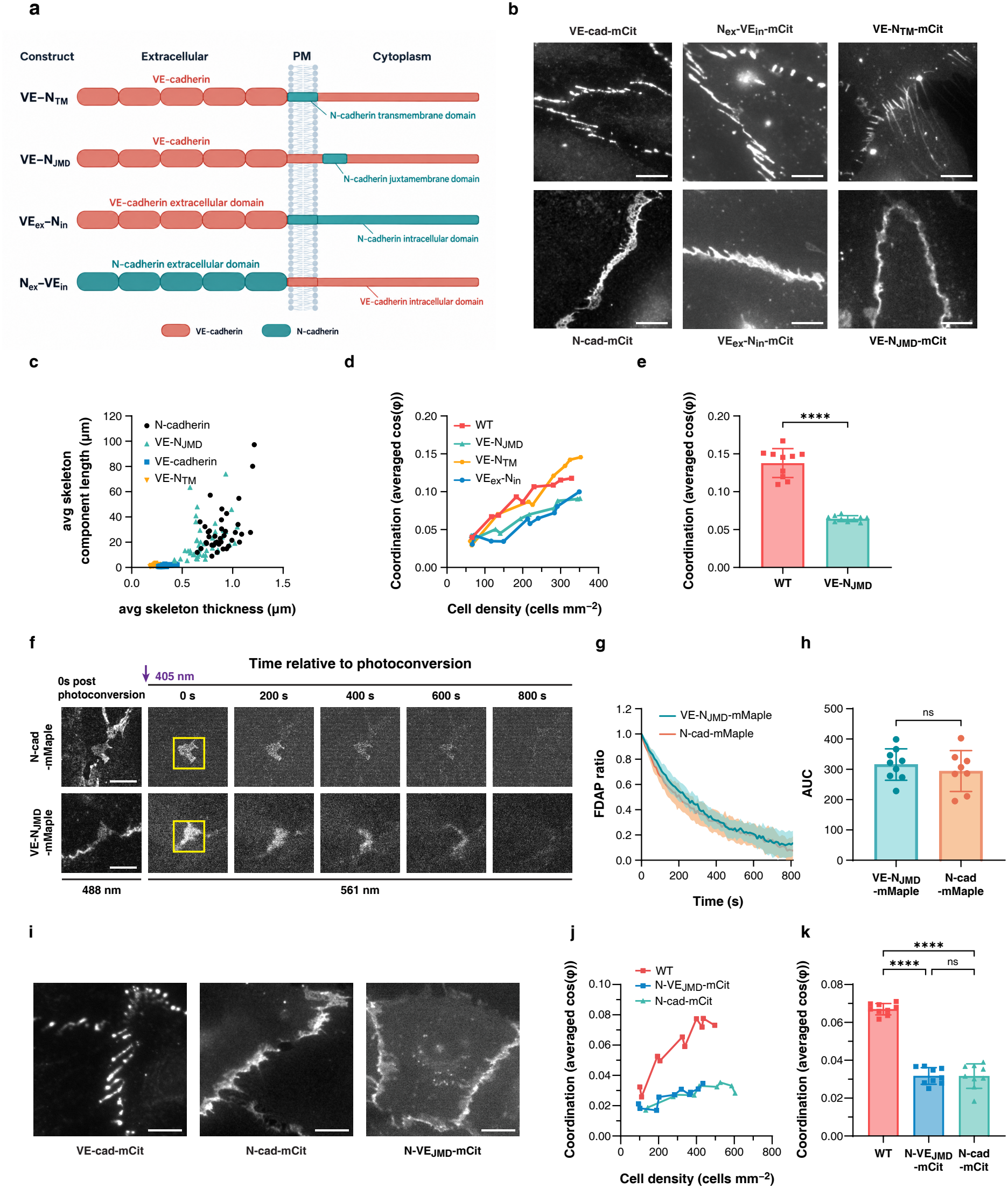
The juxtamembrane domain contributes to cadherin-specific junctional architecture and behaviour. **a**, Schematic of VE/N-cadherin chimeric constructs used for domain-swap analysis. Constructs used for morphology and coordination analyses were mCitrine tagged. VE-cadherin and N-cadherin-derived sequences are shown in orange and teal, respectively. PM, plasma membrane. **b**, Representative live-cell images of HT-HUVEC expressing the indicated mCitrine-tagged cadherins or chimeric constructs. Scale bars, 10 μm. **c**, Skeleton-based quantification of junctional morphology for the indicated constructs. Each point represents one junction; n = 38, 45, 54 and 41 junctions for N-cadherin, VE-N_JMD_, VE-cadherin and VE-N_TM_, respectively, from three independent experiments. **d**, Migration coordination plotted against cell density for HT-HUVEC expressing cadherin variants. Each point represents one field of view (FOV), from one experiment. **e**, Coordination value at matched cell density, ∼500 cells mm^−2^, for wild-type VE-cadherin and VE-N_JMD_. Data are mean ± s.d.; n = 10 wells from three independent experiments; ****P < 0.0001, unpaired t-test. **f**, Representative FDAP time series of junctional N-cadherin-mMaple or VE-N_JMD_-mMaple. Junctional localizations and signal decay after photoconversion are shown. Yellow boxes indicate photoconverted regions of interest (ROIs). Scale bars, 10 μm. **g**, FDAP ratio over time for N-cadherin-mMaple and VE-N_JMD_-mMaple. Data are mean ± s.d.; n = 9 ROIs from 9 junctions for N-cadherin and n = 8 ROIs from 8 junctions for VE-N_JMD_, from three independent experiments. **h**, Quantification of cadherin retention by area under the FDAP decay curve. Data are mean ± s.d.; n = 9 ROIs from 9 junctions for N-cadherin and n = 8 ROIs from 8 junctions for VE-N_JMD_, from three independent experiments; ns, not significant, unpaired t-test. **i**, Representative live-cell images of HT-HUVEC expressing VE-cadherin-mCitrine, N-cadherin-mCitrine or N-VE_JMD_-mCitrine. Scale bars, 10 μm. **j**, Migration coordination plotted against cell density for HT-HUVEC expressing the indicated constructs. Each point represents one FOV, from one experiment. **k**, Migration coordination at matched cell density, approximately 500 cells mm^−2^, for cells expressing the indicated constructs. Data are mean ± s.d.; n = 9 wells from three independent experiments; ****P < 0.0001; ns, not significant; one-way ANOVA with Tukey’s multiple-comparisons test.

We next asked whether this architectural shift was reflected in collective behaviour. In collective migration assays, replacing the entire VE-cadherin intracellular region with that of N-cadherin reduced coordination, and replacing only the juxtamembrane domain produced a similar effect (Fig. 3d). By contrast, replacing the transmembrane domain in VE-cadherin did not reproduce this reduction. An independent analysis at matched cell densities confirmed that VE-N_JMD_ reduced coordination relative to VE-cadherin (Fig. 3e). These results identify the N-cadherin juxtamembrane domain as a major contributor to the reduced coordination conferred by N-cadherin intracellular sequences in the VE-cadherin backbone.

The effect of the N-cadherin juxtamembrane domain extended to molecular turnover. In FDAP assays, VE-N_JMD_-mMaple decayed with kinetics similar to N-cadherin-mMaple at cell-cell junctions (Fig. 3f,g). Area-under-the-curve quantification showed no significant difference between the two constructs, consistent with an N-cadherin-like turnover state (Fig. 3h). Thus, replacing the VE-cadherin juxtamembrane domain with that of N-cadherin shifts both junctional organization and molecular turnover toward N-cadherin-like behaviour.

In contrast, the reciprocal domain swap did not produce the converse phenotype. Substituting the VE-cadherin juxtamembrane domain into N-cadherin failed to fully convert N-cadherin to a VE-cadherin-like junctional architecture (Fig. 3i). N-VE_JMD_ did not restore VE-cadherin-like coordination and remained close to N-cadherin at matched cell density (Fig. 3j,k). Thus, the N-cadherin juxtamembrane domain can confer several N-cadherin-like properties onto a VE-cadherin backbone, whereas the VE-cadherin juxtamembrane domain alone is insufficient to impose the full VE-cadherin state on N-cadherin.

### VE-cadherin-associated VASP supports endothelial junctional stability

The asymmetric domain-swap results indicated that the juxtamembrane domain is insufficient to encode the full VE-cadherin state, pointing to additional molecular determinants. We therefore examined VASP, an Ena/VASP-family actin regulator. Ena/VASP proteins localize to lamellipodial and filopodial tips, whereas VASP is also found at focal adhesions and endothelial cell-cell contacts^16,26^. Ena/VASP activity is required for vascular patterning and endothelial integrity in vivo^27^, and VASP accumulates at tension-bearing VE-cadherin-positive endothelial AJs^28^. In HT-HUVEC, endogenous VASP preferentially coincided with VE-cadherin-mCitrine, whereas its overlap with the broader N-cadherin-mCitrine signal was less pronounced (Fig. 4a,b). Using α-catenin as a VE-cadherin-independent junctional marker, we found that cell-cell contacts remained detectable after VE-cadherin loss, but VASP enrichment at these contacts was markedly reduced (Fig. 4c). VASP remained prominent at peripheral protrusive structures (Supplementary Video 4), consistent with the established localization of Ena/VASP proteins at lamellipodial protrusions^26^. Together, these observations indicate that VE-cadherin promotes junctional VASP accumulation while other VASP pools persist in the absence of VE-cadherin. We next asked whether junctional VASP responds to changes in actomyosin contractility. Increasing contractility with thrombin enhanced VASP accumulation at junctions and along contractile actin structures, whereas reducing contractility with the ROCK inhibitor Y27632 diminished junctional VASP enrichment (Fig. 4d). These observations are consistent with previous reports of tension-dependent VASP recruitment to AJs^28^. We therefore asked whether VASP might, in turn, influence the actomyosin contractile state. VASP perturbations altered phosphorylated myosin light chain (pMLC) levels in opposite directions: VASP overexpression reduced, whereas VASP knockout (VASP-KO, Extended Data Fig. 3) increased pMLC staining (Fig. 4e,f). These data indicate that VASP modulates actomyosin contractility at endothelial junctions.

**Figure 4.**
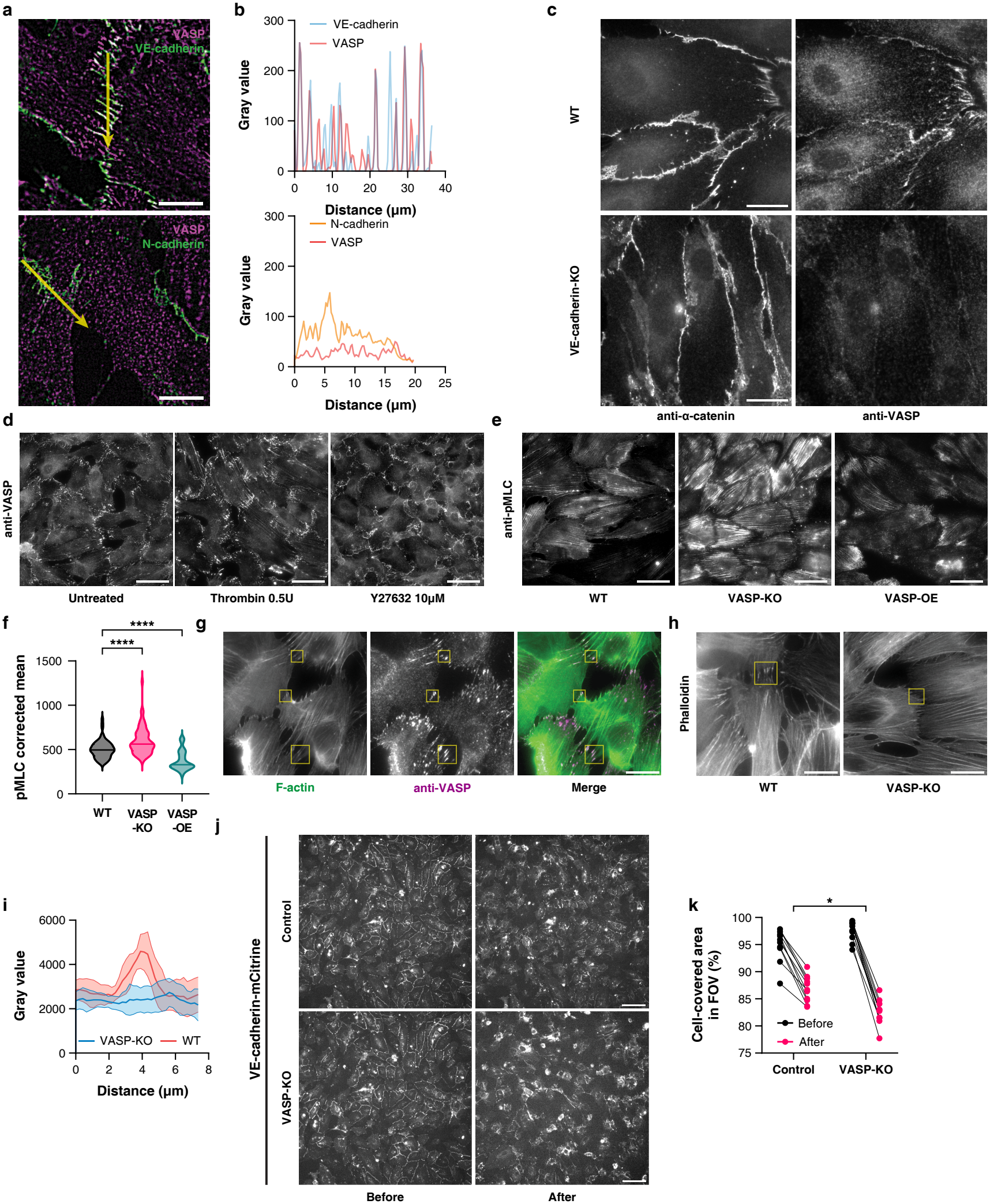
VE-cadherin-associated VASP supports endothelial junctional stability. **a**, Representative immunofluorescence images of endogenous VASP in HT-HUVEC expressing either VE-cadherin-mCitrine or N-cadherin-mCitrine. Yellow arrows indicate the positions used for line-scan analysis in b. Scale bars, 10 μm. **b**, Representative line-scan fluorescence profiles along the yellow lines in a. **c**, Representative immunofluorescence images of α-catenin and VASP in wild-type (WT) and VE-cad-KO HT-HUVEC. α-catenin was used as a VE-cadherin-independent marker of cell-cell junctions to assess junctional VASP localization following VE-cadherin loss. Scale bars, 10 μm. **d**, Representative VASP immunofluorescence images in untreated HT-HUVEC or after treatment with thrombin (0.5 U ml^−1^) or Y27632 (10 μM) for 10 min. Scale bars, 50 μm. **e**, Representative immunofluorescence images of phosphorylated myosin light chain (pMLC) in WT, VASP-overexpressing (VASP-OE) and VASP-knockout (VASP-KO) HT-HUVEC. Scale bars, 50 μm. **f**, Quantification of background-subtracted cell-level mean pMLC intensity. Each point represents one field of view; n = 71, 64 and 64 fields of view for WT, VASP-OE and VASP-KO, respectively, from three independent experiments. ****P < 0.0001; one-way ANOVA with Dunnett’s multiple-comparisons test versus WT. **g**, Representative phalloidin and VASP immunofluorescence images in WT HT-HUVEC. Scale bar, 20 μm. **h**, Representative phalloidin (F-actin) images of WT and VASP-KO HT-HUVEC. Cell-cell interfaces were identified from the continuous F-actin signal, which remained detectable in both conditions. Yellow boxes indicate the positions used for line-scan analysis. Scale bars, 20 μm. **i**, Line-scan fluorescence profiles of phalloidin intensity across junctions in WT and VASP-KO HT-HUVEC. Data are mean ± s.d.; n = 12 line scans from three independent experiments. **j**, Representative time-lapse images of control and VASP-KO HT-HUVECs stably expressing VE-cadherin-mCitrine, acquired immediately before thrombin addition (1 U/ml) and 25 min after thrombin addition. Scale bars, 100 μm. **k**, Quantification of cell-covered image area immediately before and 25 min after thrombin addition from the time-lapse sequences in j. Lines connect measurements from the same field of view (FOV). Data comprise 11 FOVs per condition, collected across three independent experiments. Coverage loss was calculated for each FOV as pretreatment minus post-treatment coverage, expressed in percentage points, and averaged within each condition in each experiment. The bracket indicates the comparison of these experiment-level mean differences between control and VASP-KO using a two-sided paired t-test, with conditions paired within each experiment (Control 11 FOV and VASP-KO 11 FOV).

We then examined how VASP relates to junctional actin organization. VASP-enriched regions coincided with local phalloidin-positive actin puncta at endothelial junctions (Fig. 4g). In VASP-KO cells, these junctional actin puncta were absent, indicating that VASP is required to maintain this local actin organization at cell-cell contacts (Fig. 4h,i). Because VE-cadherin junction stability depends on resisting contractility-induced disruption, we next tested whether VASP loss altered monolayer integrity under thrombin challenge. HT-HUVEC expressing VE-cadherin-mCitrine were imaged during thrombin treatment. VASP-KO monolayers showed a greater loss of cell-covered area than control monolayers after thrombin addition (Fig. 4j,k, Supplementary Video 5). Thus, VASP supports the ability of endothelial junctions to withstand contractility-induced mechanical stress.

Together, these results identify VASP as a cadherin-selective, contractility-sensitive component of endothelial junctions. Junctional VASP accumulates preferentially at VE-cadherin- over N-cadherin-rich contacts and depends on VE-cadherin, and VASP in turn shapes local junctional actin organization, the actomyosin contractile state and monolayer integrity under contractility-induced mechanical stress.

### N-cadherin promotes a cell-autonomous protrusive state associated with Rac activity

Because N-cadherin overexpression increased migration speed (Fig. 2a), we asked whether N-cadherin promotes endothelial dynamics mainly by altering cell-cell junctions or also by acting cell-autonomously to enhance motility. This distinction is difficult to resolve in monolayers, where edge behaviour is constrained by neighbouring cells and by junctional tension. We therefore analysed isolated HT-HUVEC expressing the membrane marker mScarlet3-CAAX, allowing cell-edge dynamics to be measured in the absence of cell-cell junctions.

Time-lapse imaging revealed a clear dependence of edge behaviour on N-cadherin expression. Wild-type cells showed intermittent edge protrusions and retractions, whereas N-cadherin-overexpressing cells displayed larger and more persistent protrusions over the imaging period. By contrast, N-cad-KO cells showed markedly reduced edge displacement and a less dynamic cell outline (Fig. 5a). To quantify this behaviour, we mapped local edge displacement along the full cell perimeter over time^29^. Spatiotemporal edge-velocity maps showed broad protrusion-retraction activity in wild-type cells, enhanced edge remodelling in N-cadherin-overexpressing cells and sparse edge activity in N-cad-KO cells (Fig. 5b). Segmentation of protrusive events confirmed that N-cadherin overexpression increased protrusion velocity, duration and event frequency, whereas N-cad-KO reduced protrusive activity (Fig. 5c). Retraction metrics showed a related pattern, with N-cadherin loss reducing retraction velocity, duration and event frequency (Fig. 5d). Thus, N-cadherin influences membrane dynamics cell-autonomously, outside the context of endothelial junctions.

**Figure 5.**
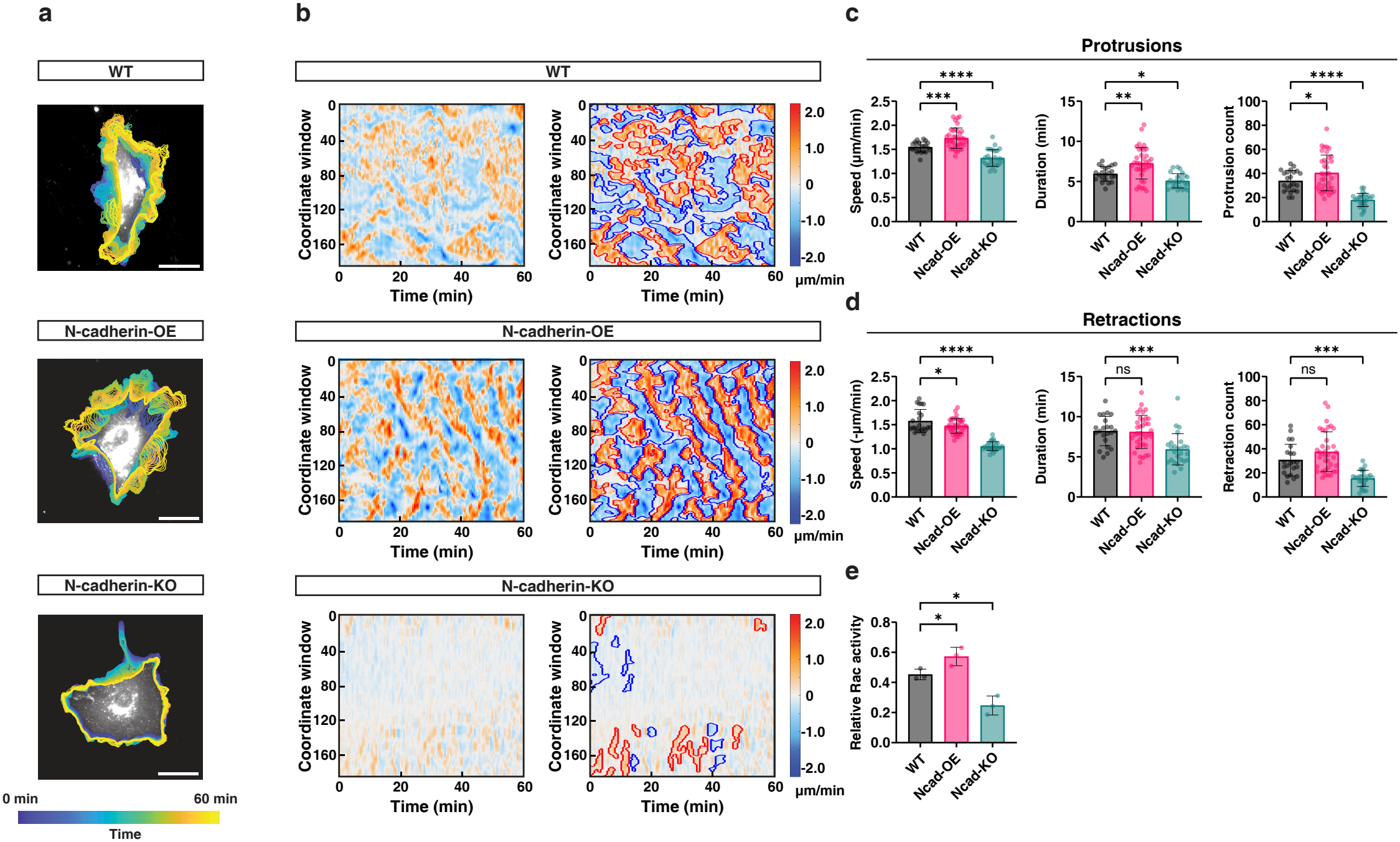
N-cadherin promotes a cell-autonomous protrusive state associated with Rac activity. **a**, Cell edge dynamics of individually plated WT, N-cadherin-overexpressing (N-cadherin-OE) and N-cad-KO HT-HUVEC expressing mScarlet3-CAAX. Cell outlines are colour-coded over 60 min. Scale bar, 20 μm. **b**, Representative spatiotemporal edge-velocity maps for the indicated conditions. Orange indicates protrusion and blue indicates retraction. Left, cell-edge velocity maps. Right, segmented protrusion and retraction events (Materials & Methods). **c, d** Quantification of protrusion and retraction velocity, duration and event frequency for WT, N-cadherin-OE and N-cadherin-KO HT-HUVEC. Data are mean ± s.d. from three independent experiments averaged per cell, from n = 22, 37 and 26 cells for WT, N-cadherin-OE and N-cadherin-KO, respectively. Statistical significance was determined by one-way ANOVA with Dunnett’s multiple-comparisons test. *P < 0.05, **P < 0.01, ***P < 0.001 and ****P < 0.0001; ns, not significant. **e**, Relative Rac activity measured by G-LISA in confluent monolayers of WT, N-cad-OE, and N-cad-KO HT-HUVEC. Data are mean ± s.d.; from three independent experiments. * P < 0.05; one-way ANOVA with Dunnett’s multiple-comparisons test.

To determine whether these changes reflected a general consequence of cadherin loss, we performed the same single-cell edge-dynamics analysis following VE-cadherin deletion. In contrast to N-cadherin loss, VE-cad-KO did not detectably alter cell-autonomous protrusion or retraction speed, duration or event frequency relative to wild-type cells (Extended Data Fig. 4a,b). Thus, the effects of N-cadherin depletion on cell edge protrusion-retraction cycles are not reproduced by loss of VE-cadherin, supporting a preferential role for N-cadherin in cell-autonomous edge dynamics.

Given this association between N-cadherin abundance and protrusive dynamics, we next asked whether N-cadherin perturbation was accompanied by changes in Rac activity. Using a G-LISA assay in confluent endothelial monolayers, we found that N-cad-KO reduced Rac activity, whereas N-cadherin overexpression increased Rac activity relative to wild-type cells (Fig. 5e). Although this assay does not establish Rac as the causal mediator of the single-cell protrusion phenotype, it shows that N-cadherin abundance is coupled to a Rac-active signalling state in endothelial cells.

### Disturbed flow and acute contractility remodel the endothelial cadherin balance

Having defined VE-cadherin and N-cadherin as cadherins with distinct effects on junctional stability and endothelial dynamics, we next asked whether mechanical environments associated with vascular dysfunction remodel this cadherin balance. We analysed a dataset in which telomerase-immortalized human aortic endothelial cells (TeloHAECs) had been exposed to either atheroprotective unidirectional flow (UF) or atheroprone disturbed flow (DF) using a cone-plate system (Fig. 6a)^30^ RNA sequencing results obtained after 24 h of flow revealed a coordinated remodelling of cadherin and junction-associated genes under DF. Relative to UF, DF increased CDH2 expression 1.80-fold (log_2_ fold change, 0.85; adjusted P = 1.37 × 10^−8^), while reducing CDH5, VASP and VCL expression by 22%, 33% and 27%, respectively (log_2_ fold changes, -0.36, -0.59 and -0.45; adjusted P = 0.0276, 0.00171 and 0.00108, respectively; Fig. 6b). We additionally examined VCL, encoding vinculin, a force-responsive regulator of endothelial AJs^11^. Vinculin recruits Mena/VASP to support junctional actin assembly in epithelial cells, and recent in vitro reconstitution has demonstrated actomyosin-dependent assembly of α-catenin-vinculin-VASP machinery^31,32^. These changes are consistent with a transcriptional reweighting away from a VE-cadherin-associated stability program and towards increased N-cadherin availability.

**Figure 6.**
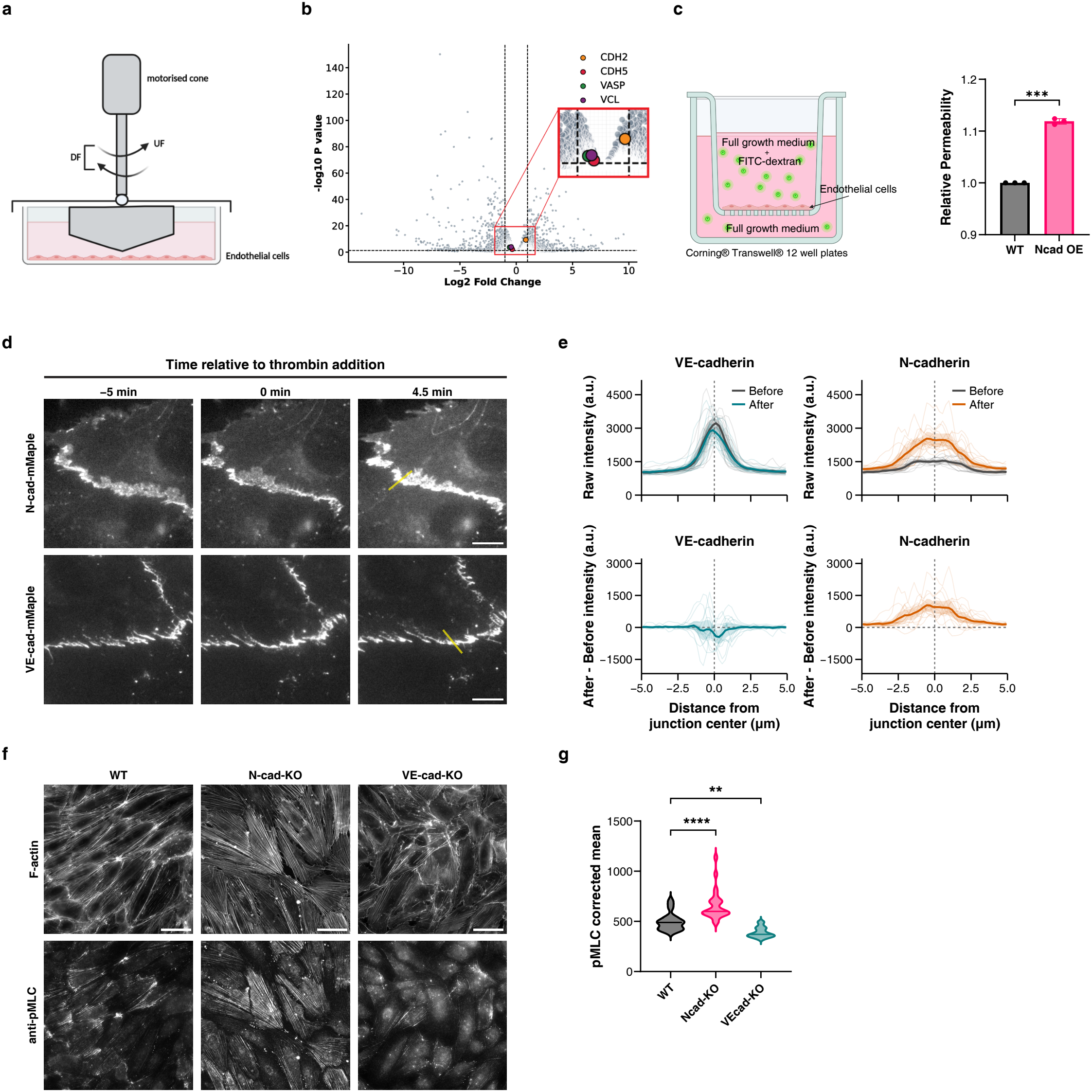
Disturbed flow and acute contractility remodel the endothelial cadherin balance. **a**, Schematic of the cone-plate flow system used to expose endothelial monolayers to unidirectional flow (UF) or disturbed flow (DF). **b**, Volcano plot of differential gene expression in TeloHAECs exposed to DF relative to UF for 24 h. The x axis shows log_2_ fold changes and the y axis shows −log_10_ adjusted P value. Vertical dashed lines indicate log_2_ fold-change thresholds of -1 and +1, and the horizontal dashed line indicates an adjusted P-value threshold of 0.05. CDH2, CDH5, VASP and VCL are highlighted. **c**, FITC-dextran transwell permeability assay using WT and N-cadherin-overexpressing (Ncad-OE) HT-HUVEC monolayers. Data are mean ± s.d. from three independent experiments; ***P < 0.001, unpaired two-tailed Student’s t-test. **d**, Representative frames from live-cell time-lapse imaging of HT-HUVECs expressing N-cadherin-mMaple or VE-cadherin-mMaple, before and after thrombin addition at the indicated times relative to addition. Thrombin was used at 0.1 U ml^−1^, a sub-disruptive concentration selected to increase actomyosin contractility without inducing overt junction breakage. Yellow lines indicate representative positions used for line-scan analysis. Scale bars, 10 μm. **e**, Line-scan profiles of VE-cadherin-mMaple and N-cadherin-mMaple fluorescence across junctions before and after thrombin addition. Thin lines indicate individual junctions and thick lines indicate the mean. Upper plots show raw fluorescence intensity before and after thrombin stimulation. Lower plots show after-minus-before intensity profiles. Data are from 15 junctions for each cadherin across three independent experiments. **f**, Representative immunofluorescence images of F-actin (phalloidin) and phosphorylated myosin light chain (pMLC) staining in WT, VE-cad-KO and N-cad-KO HT-HUVEC. Scale bar, 50 μm. **g**, Quantification of background-subtracted mean pMLC intensity in WT (n=70 FOVs), Ncad-KO (n=63 FOVs) and VEcad-KO (n=65 FOVs) HT-HUVEC. Violin plots show the distribution of measurements from three independent experiments. **P < 0.01 and ****P < 0.0001; one-way ANOVA with Dunnett’s multiple-comparisons test.

We then tested whether increased N-cadherin abundance was sufficient to alter barrier function. HT-HUVEC monolayers overexpressing N-cadherin showed increased fluorescent dextran permeability compared with wild-type monolayers (Fig. 6c). This result links N-cadherin elevation to a more permeable endothelial state and provides a functional consequence for the cadherin balance shift observed under disturbed flow.

Mechanical remodelling of junctions may also occur acutely, independently of transcriptional changes. We therefore examined how cadherin localization responds to a rapid increase in actomyosin contractility. HT-HUVEC expressing N-cadherin-mMaple or VE-cadherin-mMaple were stimulated with thrombin, and junctional fluorescence (without photoconversion) was followed over time (Fig. 6d, Supplementary Video 6). Line-scan analysis showed that thrombin increased N-cadherin signal across the junctional region. VE-cadherin did not show a comparable increase under the same condition (Fig. 6e). This indicates that acute contractility preferentially promotes N-cadherin accumulation at endothelial junctions.

We next assessed whether the two cadherins were associated with distinct basal actomyosin states. F-actin staining showed aligned stress-fibre arrays across neighbouring wild-type and N-cad-KO cells, whereas VE-cad-KO monolayers exhibited a more disorganized network with less apparent alignment between cells (Fig. 6f). Quantification of pMLC staining showed that loss of N-cadherin increased pMLC levels, whereas loss of VE-cadherin reduced pMLC levels relative to wild-type cells (Fig. 6g). These opposing effects indicate that VE-cadherin and N-cadherin are embedded in different actomyosin regulatory states.

Together, these data indicate that mechanical cues shift the endothelial cadherin balance toward N-cadherin **-** transcriptionally under disturbed flow and acutely under increased contractility **-** at a cost to barrier function.

### Comparative proximity labelling identifies cadherin-biased molecular neighbourhoods

We next asked whether the functional differences between VE- and N-cadherin are reflected in distinct molecular neighbourhoods at endothelial junctions. To identify proteins preferentially associated with the molecular neighbourhood of either cadherin, we used a reciprocal miniTurbo (BioID)^33^ strategy in CRISPR-engineered HT-HUVEC. N-cadherin-deficient cells expressing VE-cadherin-miniTurbo and VE-cadherin-deficient cells expressing N-cadherin-miniTurbo were biotin labelled and lysates subjected to streptavidin enrichment and mass spectrometry. The two datasets were then compared directly, with each serving as the reference for the other (Fig. 7a). Because the comparison is relative, components shared by both cadherin complexes are not expected to emerge as biased.

**Figure 7.**
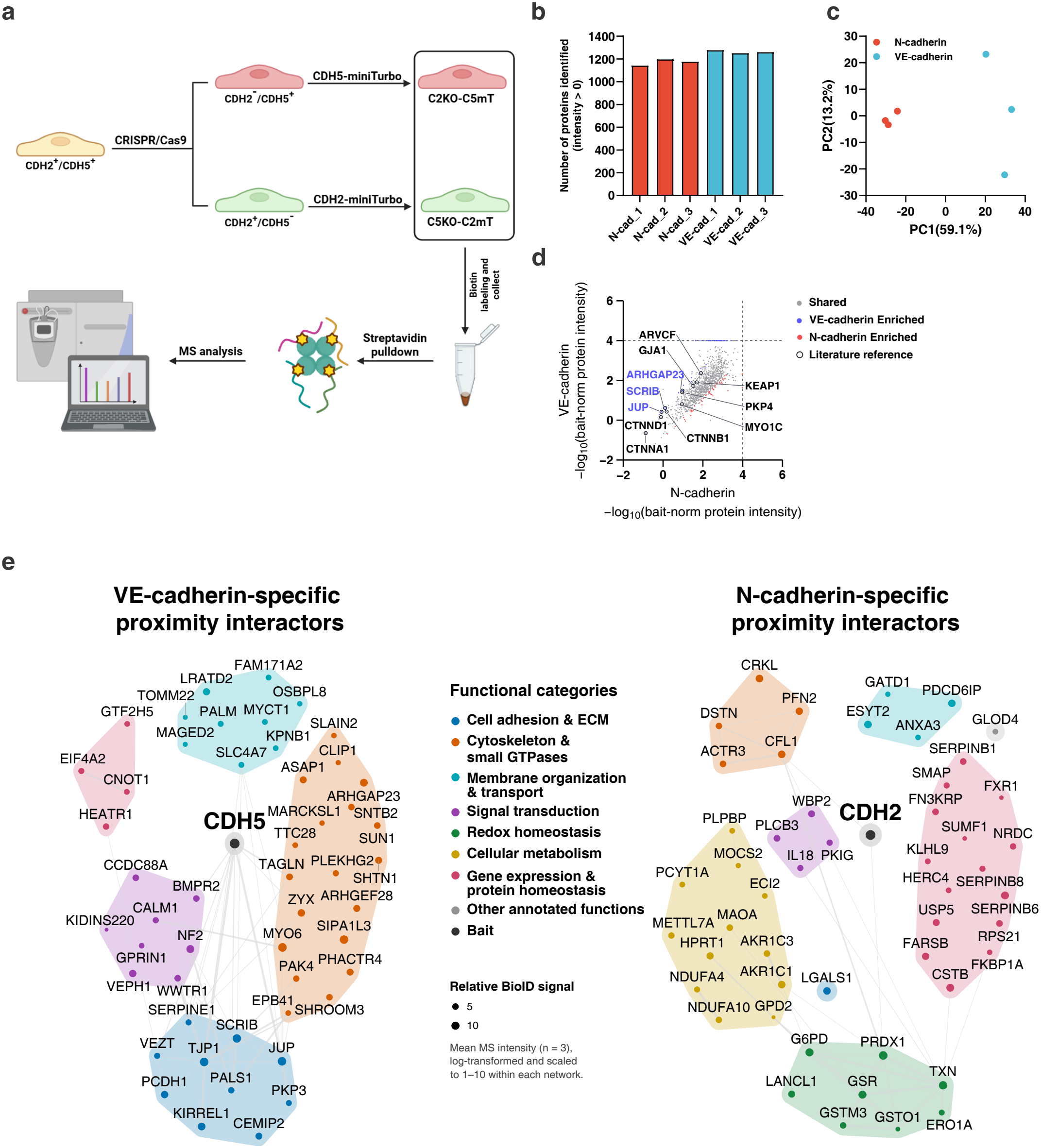
Comparative proximity labelling identifies cadherin-biased molecular neighbourhoods. **a**, Schematic of the reciprocal proximity-labelling strategy used to map cadherin-type-specific molecular neighbourhoods in CRISPR-engineered HT-HUVEC. N-cad-KO cells expressing VE-cadherin-miniTurbo and VE-cad-KO cells expressing N-cadherin-miniTurbo were biotin-labelled, followed by streptavidin pulldown and mass spectrometry. **b**, Number of proteins identified with intensity greater than zero in each of three biological replicates per condition. **c**, Principal component analysis of bait-normalized protein intensities from VE-cadherin and N-cadherin proximity-labelling datasets. Each point represents one biological replicate. **d**, Scatter plot of bait-normalized and -log_10_-transformed protein intensities for VE-cadherin and N-cadherin; higher values therefore correspond to lower normalized intensities. Each dot represents one protein. For plotting, zero normalized intensities were assigned a value of 10^−4^, corresponding to 4 on the transformed axes (dashed lines). The 50 most enriched candidates for N-cadherin (red) and VE-cadherin (blue) were ranked by fold enrichment after applying the selection criteria of |log_2_ fold change| > 1 and P < 0.05 (two-sided Welch’s t-test). Grey dots indicate all other plotted proteins. Labelled black open circles mark selected previously reported VE-cadherin interactors. **e**, STRING networks of the top 50 cadherin-biased proximity candidates for each cadherin, with the corresponding bait included. Node colours and shaded regions indicate manually curated functional categories, defined consistently across both networks. Node size represents a relative BioID signal score (1-10), scaled separately within each network.

The proteomic datasets showed comparable depth across biological replicates, with ∼1,200 proteins detected per replicate (Fig. 7b, Supplementary Tables 1-4). Principal component analysis of bait-normalized intensities separated the two datasets along the first principal component, which accounted for 59.1% of the variance, with replicates clustering by condition (Fig. 7c). We then compared log_2_-transformed normalized intensities between the two cadherins and selected the top cadherin-biased candidates using fold enrichment together with Welch’s t-test at p < 0.05 (Fig. 7d,e, Supplementary Tables 1-4). These candidates were treated as proximity-defined molecular neighbourhoods rather than direct physical interactors.

We next examined proteins previously reported as VE-cadherin interactors^34,35^. Many were detected in both datasets without cadherin bias, including α-catenin (CTNNA1), β-catenin (CTNNB1) and p120-catenin (CTNND1), the juxtamembrane-binding proteins ARVCF and PKP4, together with KEAP1, connexin-43 (GJA1) and MYO1C - consistent with a VE-cadherin interactome that is largely shared with N-cadherin at the same junctional interface (Fig. 7d). By contrast, three previously reported interactors were VE-cadherin-biased: ARHGAP23, SCRIB and plakoglobin (JUP). Plakoglobin associates with endothelial junctions as they mature and become cytoskeleton-anchored^1^, and its VE-cadherin bias here is consistent with the stable, clustered VE-cadherin state described above (Fig 7d, Supplementary Tables 1-4).

VE-cadherin-proximal candidates additionally included junctional scaffolding proteins such as ZO-1 (TJP1) and VEZT, together with actin-associated or mechanosensitive proteins including zyxin (ZYX) and SHROOM3 (Fig. 7d,e). The network also contained Rho-family GTPase regulators, including the RhoA-specific GEF p190RhoGEF (ARHGEF28)^36^, the Rac/Cdc42 GEF PLEKHG2^37^, and the RhoGAP ARHGAP23 (Fig. 7d,e).

By contrast, functional annotation of the N-cadherin-biased candidates highlighted proteins involved in membrane organization, cytoskeletal regulation and metabolism (Fig. 7e). This network included CRKL, a signalling adaptor associated with Rac-linked pathways, together with the actin-remodelling proteins cofilin-1 (CFL1) and destrin/ADF (DSTN). These candidates align with the N-cadherin-dependent increase in edge dynamics and Rac activity observed above. The N-cadherin-proximal network also contained redox and metabolic candidates, including G6PD and thioredoxin or peroxiredoxin-related proteins. This suggests that N-cadherin-enriched regions may be coupled to the metabolic and oxidative-stress demands associated with dynamic membrane remodelling.

These compositions match the stable and dynamic junctional states defined above for VE-cadherin and N-cadherin, respectively. The functional categories were not part of the selection criterion, which used fold enrichment and significance alone. The associations provide candidate molecular links to the junctional properties described here and will require functional validation.

## DISCUSSION

The coexistence of VE-cadherin and N-cadherin in endothelial cells has been difficult to reconcile with a simple adhesive hierarchy. VE-cadherin is a central component of endothelial AJs and is essential for vascular integrity and development^5,6^. By contrast, the role of N-cadherin has been less straightforward. N-cadherin has established functions in endothelial-mural cell interactions and pericyte recruitment during vascular development^8,38,39^, whereas its contribution to homotypic endothelial cell-cell adhesion has remained debated. Early work described N-cadherin as predominantly diffuse relative to junctional VE-cadherin^3^, while subsequent studies demonstrated junctional N-cadherin and identified roles in regulating VE-cadherin expression, junction assembly, and endothelial signalling^4,40^. Our findings reconcile these observations by showing that the two cadherins can coexist at the same endothelial interface without functioning as interchangeable adhesion systems. Instead, they support distinct but complementary junctional states: VE-cadherin is associated with clustered, persistent and mechanically resilient contacts, whereas N-cadherin supports a more dynamic state associated with rapid turnover, protrusive behaviour and Rac activity. We therefore propose that endothelial junctions operate as a cadherin rheostat, in which the relative contributions of VE-cadherin- and N-cadherin-associated states tune the balance between junctional cohesion and cellular plasticity. A conceptually related division of labour was recently described in hepatocytes, where co-expressed E-cadherin and N-cadherin are jointly required for hepatic polarity and bile-canaliculus formation but exert opposing effects on RhoA through distinct molecular pathways^41^. Together with our findings, this suggests that dual expression of classical cadherins may represent a broader strategy for supporting a common tissue-level function while partitioning cadherin-specific junctional and signalling roles.

One molecular feature of the VE-cadherin-associated state is the preferential accumulation of VASP at VE-cadherin-rich junctions. This finding extends previous work establishing specialized adhesive and mechanical properties of VE-cadherin junctions and implicating VASP in endothelial junctional actin organization^14,16,23^. VE-cadherin loss markedly reduced VASP enrichment at α-catenin-positive cell-cell contacts, linking junctional VASP accumulation to the VE-cadherin state. Moreover, the increase in junctional VASP following thrombin treatment and its reduction following ROCK inhibition are consistent with the tension-sensitive junctional localization reported previously^28^. One possibility is that the greater rupture resistance and persistence of VE-cadherin homophilic adhesion create force-bearing junctional microdomains in which actomyosin-generated tension is maintained long enough to favour VASP accumulation at the junctional actin interface^14,28^. Our functional perturbations extend these observations: altering VASP abundance changed pMLC levels and junctional actin organization, and VASP loss reduced monolayer resistance to contractility-induced disruption. Together, these findings support a functional role for VE-cadherin-associated VASP in junctional actin organization and mechanical stability. However, our experiments do not directly establish whether VASP polymerizes actin at VE-cadherin-rich junctions or alters force transmission across individual cell-cell contacts.

Beyond its role at cell-cell contacts, N-cadherin supports a motile, protrusive endothelial state. VE-cadherin loss reduced migration and coordination at the monolayer level but left single-cell edge dynamics intact, indicating that VE-cadherin is particularly important for coordinating cells within a collective, whereas N-cadherin additionally promotes cell-autonomous protrusive activity. Rac provides a plausible signalling link to this phenotype, given its established role in lamellipodial actin assembly and membrane protrusion^42,43^. In our system, N-cadherin abundance correlated with Rac activity, although the signalling mechanism underlying this response remains to be established.

The domain-swap experiments indicate that cadherin-specific behaviour is partly encoded by the juxtamembrane domain. Replacing the VE-cadherin juxtamembrane domain with that of N-cadherin shifted junctional morphology, molecular turnover and coordination during collective migration toward N-cadherin-like behaviour. The reciprocal swap did not fully convert N-cadherin into a VE-cadherin-like state. This asymmetry suggests that acquiring N-cadherin-like plasticity requires domain features that accelerate turnover or reduce cohesive organization, whereas full VE-cadherin-like stability requires additional structural and molecular features. The juxtamembrane domain is a strong candidate for such regulation because it binds p120-catenin, which controls cadherin stability and endocytosis at cell-cell junctions^44–46^. p120-catenin also exists in multiple isoforms that differ in regulatory domains and have been linked to distinct effects on Rho-family signalling and cadherin dynamics^46–48^. ARVCF, a related subfamily member, was recently shown to occupy a pool of VE-cadherin that is unbound from p120-catenin and to be required for junctional stability, barrier function and collective migration in endothelial cells^34^. In our proximity comparison, p120-catenin, ARVCF and PKP4 were detected without cadherin bias, as expected for partners shared by both juxtamembrane domains. The two domains may therefore differ in isoform usage or in the relative occupancy of these partners rather than in which family members are present - distinctions that bulk proximity labelling cannot resolve, and that will require isoform-specific imaging, biochemical mapping and functional rescue.

The N-cadherin-biased proximity map included CRKL, cofilin-1 and destrin/ADF. CRKL can promote adhesion-dependent Rac1 activation^49^, whereas cofilin-1 and destrin/ADF regulate actin turnover and are subject to phosphorylation-dependent control downstream of Rac-PAK-LIMK signalling^50,51^. This composition is consistent with the broader junctional distribution of N-cadherin observed by imaging (Fig. 1a-c). These proteins therefore provide candidate links to Rac signalling and actin remodelling, although their functional contributions to N-cadherin-dependent endothelial dynamics remain to be established.

Among the proteins preferentially enriched around VE-cadherin were junctional and barrier-associated candidates, including ZO-1 and VEZT, together with actin-linked or mechanosensitive candidates such as zyxin and SHROOM3. The VE-cadherin-biased set contained both GEFs (p190RhoGEF, PLEKHG2) and a GAP (ARHGAP23) for Rho-family GTPases, suggesting a neighbourhood equipped for local activation as well as inactivation. The VE-cadherin-proximal network also contained the Hippo pathway regulator merlin (NF2) and the transcriptional co-activator TAZ (WWTR1). Merlin associates with AJs and acts upstream of Hippo signalling to restrain YAP/TAZ, and cadherin-based contacts have been linked to contact inhibition of proliferation through this pathway^52–55^. The proximity of these proteins to VE-cadherin would be consistent with stable VE-cadherin-rich junctions favouring a growth-restrained, quiescent state, whereas a shift toward N-cadherin, as under disturbed flow, could relax this restraint. Our study does not directly test proliferation, or YAP/TAZ activity, so these candidates should therefore be viewed as entry points for future work on how endothelial junction stability may intersect with growth control.

VASP, which our imaging detected at VE-cadherin-rich junctions, was detected in both proximity-labelling datasets without VE-cadherin bias. One possibility is that VE-cadherin loss removes a junctional sink for VASP, increasing the fraction of VASP at peripheral protrusive structures (Fig. 4c and Supplementary Video 4), where it would be accessible to the more broadly distributed N-cadherin-miniTurbo bait. MYO1C is a comparable case: reported as the effector coupling SCRIB to VE-cadherin junctions^35^, it was also detected in both datasets without bias. Proteins with VE-cadherin-associated functions need not emerge as VE-cadherin-biased in a reciprocal comparison. Notably, zyxin, which recruits VASP to tension-bearing AJs^28^, was VE-cadherin-biased, consistent with VE-cadherin promoting a VASP-recruiting junctional environment rather than binding VASP directly. Our imaging and perturbation data therefore remain the primary evidence that VE-cadherin promotes junctional VASP accumulation.

The disturbed-flow analysis and acute-contractility experiments further suggest that this cadherin rheostat is mechanically reprogrammable. Disturbed flow is a well-established atheroprone stimulus that alters endothelial gene expression, barrier function and inflammatory state^56,57^. In our human aortic endothelial flow model, disturbed flow increased CDH2 and reduced CDH5, VASP and VCL. This transcriptional shift moves the endothelium away from a VE-cadherin-associated stability module and toward an N-cadherin-enriched state. N-cadherin overexpression increased dextran permeability, linking N-cadherin abundance to impaired barrier function. Acute thrombin-induced contractility further increased N-cadherin accumulation at junctions, whereas VE-cadherin did not show a comparable increase. Together, these observations suggest that mechanical stress can remodel endothelial junctions through two related inputs. One is a slower transcriptional change in cadherin balance. The other is a rapid contractility-dependent enrichment of N-cadherin at junctions. Whether the same reweighting occurs in the intact arterial wall, where mechanical, inflammatory and matrix cues act together, can now be tested in vivo.

Rather than functioning as opposing ‘good’ and ‘bad’ cadherins, VE-cadherin and N-cadherin likely contribute complementary properties to the same endothelial junctional interface. Their coexistence may allow endothelial contacts to combine cohesion with the capacity for local remodelling. Under homeostatic conditions, VE-cadherin-rich junctions provide strong adhesion and barrier integrity, whereas the more dynamic N-cadherin pool may preserve junctional adaptability. Under chronic or excessive mechanical challenge, reweighting towards an N-cadherin-enriched state may further facilitate contact remodelling, possibly through junction-associated lamellipodia^24,25^, and help maintain monolayer continuity under load, but at the cost of increased paracellular permeability. Such a trade-off would be especially relevant in vascular regions exposed to disturbed flow, where endothelial dysfunction and barrier leakage contribute to atherogenesis^56,57^. This interpretation is also consistent with recent therapeutic work showing that N-cadherin-targeted melanin nanoparticles can reverse endothelial-mesenchymal transition and restore impaired endothelial barrier features in activated endothelial cells^58^. Persistent N-cadherin-associated states can therefore contribute to pathological endothelial remodelling, a condition distinct from the acute shift described here.

In summary, VE-cadherin and N-cadherin are not redundant in endothelial cells. VE-cadherin forms clustered, force-resistant junctions linked to a VASP-dependent actin module, whereas N-cadherin supports rapid turnover, protrusions and Rac activity. Disturbed flow and acute contractility shift this balance toward N-cadherin, at a cost of barrier function. Co-expressing both cadherins may allow endothelial cells to tune junctional stability to their mechanical environment.

## MATERIALS AND METHODS

### Cell culture

Human telomerase reverse transcriptase-immortalized human umbilical vein endothelial cells (HT-HUVEC), derived from primary HUVEC obtained from mixed-sex donors and transduced with hTERT, were utilized as previously described^23^. Cells were maintained in either Endothelial Cell Growth Medium 2 (PromoCell, C-22011) or EndoGRO VEGF medium (Millipore Sigma, SCME002), each supplemented with 50 μg/mL hygromycin. To generate HT-HUVEC stably expressing fluorescently tagged cadherins and their variant constructs, we performed lentiviral transduction followed by antibiotic selection using 10 μg/mL blasticidin, 0.5 μg/mL puromycin or 500 μg/mL G418. Cells co-expressing multiple fluorescently tagged cadherins or other constructs were established through sequential rounds of lentiviral transduction and corresponding antibiotic selections. Stably transduced cells were cultured in media containing selection antibiotics as appropriate. Lentiviral particles were produced using HEK293FT cells (not authenticated), which were grown in DMEM (Thermo Fisher Scientific, 11965092) supplemented with 10% fetal bovine serum (FBS; Corning, 35-077-CV) and 1% GlutaMAX (Thermo Fisher Scientific, 35050061). All cell cultures were maintained without antimicrobial agents, and the absence of mycoplasma contamination was routinely confirmed via PCR testing^59^.

MCF10A human mammary epithelial cells (ATCC) were maintained in DMEM/F12 (Thermo Fisher Scientific, 10565018) supplemented with 5% horse serum (Gibco, Thermo Fisher Scientific, 26050088), 20 ng/mL epidermal growth factor (EGF; Gibco, Thermo Fisher Scientific, PHG0311L), 0.5 µg/mL hydrocortisone (ACROS Organics, Fisher Scientific, AC352450010), 100 ng/mL cholera toxin from Vibrio cholerae (Sigma-Aldrich, C8051-1MG) and 10 µg/mL insulin (Sigma-Aldrich, I0516-5ML) at 37 °C and 5% CO_2_. To generate cells stably expressing VE-cadherin-mCitrine, MCF10A cells were transduced with lentivirus carrying pLV-VE-cadherin-mCitrine-IRES-puro and selected with 0.5 μg/mL puromycin. For imaging, 15,000 cells per well were seeded onto collagen-coated glass-bottom 96-well plates and imaged 24 h later under the same conditions used for HT-HUVECs.

### Antibodies and reagents

Mouse monoclonal anti-VE-cadherin was purchased from BD Transduction Laboratories (610252, used at 1:400), rabbit monoclonal anti-N-cadherin was purchased from SinoBiological (11039-R017, used at 1:100). Rabbit anti-phospho MLC2 Ser19 was purchased from Cell Signaling Technology (3671S, used at 1:400), rabbit polyclonal anti-α-Catenin was purchased from Sigma-Aldrich (C2081-.2ML, used at 1:400), Alexa Fluor 594-conjugated mouse monoclonal anti-α-catenin (G-11; Santa Cruz Biotechnology, sc-9988 AF594), mouse anti-GAPDH (MA5-15738, used at 1:2,000) from Thermo Fisher Scientific, rabbit monoclonal anti-VASP (#3132, used at 1:400) was purchased from Cell Signaling Technology. Pharmacological agents included thrombin (MilliporeSigma, T4648-1KU) and Y27632 (Cedarlane Labs, Y1000-1MG). Phalloidin conjugated to AlexaFluor 488 was from Cell Signaling Technology (8878S), Hoechst 33342 from Thermo Fisher Scientific (H3570), AlexaFluor-conjugated secondary antibodies (used at 1:1000) from Thermo Fisher Scientific, IRDye800CW and IRDye680RD-conjugated secondary antibodies from LI-COR Biosciences. Bovine Collagen Type I from Advanced Biomatrix (5005-100ML), 16% paraformaldehyde solution from Fisher Scientific (50-980-487), BSA from BioShop Canada (ALB001.250), hygromycin, blasticidin, puromycin and Neomycin/G418 were from Invivogen (ant-hg-1, ant-bl-1, ant-pr-1, ant-gn-1, respectively).

### DNA constructs

pLV-VE-cadherin-mCitrine-IRES-puro (Addgene 85143) and pLV-VE-cadherin-mRuby3-IRES-puro (Addgene 85144) have been described previously^23^.

pLV-N-cadherin-mCitrine-IRES-puro was generated by PCR-amplifying the N-cadherin coding sequence from a HT-HUVEC-derived cDNA library and inserting it into EcoRI/AgeI-digested pLV-VE-cadherin-mCitrine-IRES-puro using Gibson assembly. pLV-N-cadherin-mRuby3-IRES-Neo was generated by Gibson assembly using the pLV-EF1α-IRES-Neo backbone (Addgene # 85139). The N-cadherin coding region was PCR-amplified from pLV-N-cadherin-mCitrine-NeoR, and the mRuby3 fragment was amplified from pLV-VE-cadherin-mRuby3-Blast before assembly to generate a C-terminally mRuby3-tagged N-cadherin construct.

To generate pLV-LentiCRISPRv2-VE-cadherin-KO, pLV-LentiCRISPRv2-N-cadherin-KO and pLV-LentiCRISPRv2-VASP-KO, gene-specific oligonucleotides (Integrated DNA Technologies) were annealed and cloned into BsmBI-v2-digested LentiCRISPR v2 (a gift from Feng Zhang; Addgene plasmid #52961). The oligonucleotide sequences, including cloning overhangs and written in the 5′-3′ direction, were as follows:

VE-cadherin

Forward: CACCGAACAACCGATGCGTGAACAC

Reverse: AAACGTGTTCACGCATCGGTTGTTC

N-cadherin

Forward: CACCGATAATGAAGATACCAGTTGG

Reverse: AAACCCAACTGGTATCTTCATTATC

VASP

Forward: CACCGGTATTACTGATATTGGTGGG

Reverse: AAACCCCACCAATATCAGTAATACC

To create pLV-VE-cadherin-mMaple-IRES-puro, the mMaple fluorescent protein sequence was PCR-amplified from pUC-mMaple-Kan (a gift from Dr. Rodrigo Reyes) and inserted into NotI/AgeI-digested pLV-VE-cadherin-mCitrine-IRES-puro via Gibson assembly. Similarly, pLV-N-cadherin-mMaple-IRES-puro was constructed by amplifying mMaple from the same template and inserting it into NotI/AgeI-digested pLV-N-cadherin-mCitrine-IRES-puro.

pLV-mRuby3-VASP-IRES-Neo was generated by PCR-amplifying the VASP coding sequence from a HT-HUVEC-derived cDNA library and inserting it into BsrGI/EcoRI-digested pLV-mRuby3-MLC-IRES-Neo (Addgene plasmid #222635) using Gibson assembly.

pLV-mScarlet3-CAAX-IRES-Blast was generated from the previously described pLV-mScarlet3-CAAX-IRES-Puro (Addgene plasmid #222639) by replacing the puromycin-resistance cassette with a blasticidin-resistance cassette^29^.

pLV-VE-cadherin-miniTurbo-IRES-Blast and pLV-N-cadherin-miniTurbo-IRES-Blast were generated by Gibson assembly using a pLV-EF1α-IRES-Blast backbone (Addgene plasmid #85133). Full-length CDH5 and CDH2 coding sequences were PCR-amplified from pLV-VE-cadherin-mCitrine-IRES-puro and pLV-N-cadherin-mCitrine-IRES-puro, respectively. The 3×FLAG-miniTurbo cassette was derived from the C-pSTV6 miniTurbo lentiviral destination vector (also designated pSTV6-C-mTurbo pDest)^60^. The resulting constructs encoded C-terminal 3×FLAG-miniTurbo fusions to full-length VE-cadherin or N-cadherin.

Residue numbering for all cadherin chimeras refers to the canonical human UniProt sequences of VE-cadherin/CDH5 (UniProt P33151-1; 784 amino acids) and N-cadherin/CDH2 (UniProt P19022-1; 906 amino acids). According to UniProt topology annotations, the transmembrane and cytoplasmic regions comprise residues AA600-AA620 and AA621-AA784, respectively, in VE-cadherin, and residues AA725-AA745 and AA746-AA906, respectively, in N-cadherin. For the juxtamembrane-domain swaps, the exchanged membrane-proximal cytoplasmic regions were operationally defined as VE-cadherin residues AA623-AA674 and N-cadherin residues AA747-AA799, consistent with the established localization of the p120-catenin-binding regulatory region within the membrane-proximal cadherin cytoplasmic tail.

pLV-VE-N_TM_-mCitrine-IRES-Puro encoded the chimeric protein VE-cadherin(AA1-AA599)-N-cadherin(AA725-AA745)-VE-cadherin(AA621-AA784)-mCitrine, in which the VE-cadherin transmembrane helix was replaced by that of N-cadherin. The VE-cadherin N-terminal and cytoplasmic regions were amplified from pLV-VE-cadherin-mCitrine-IRES-puro, and the N-cadherin transmembrane sequence was introduced in two successive PCR steps using primers encoding the corresponding CDH2 sequence. The resulting fragments were assembled in frame by Gibson assembly into the EcoRI-NotI-digested pLV-VE-cadherin-mCitrine-IRES-puro backbone.

pLV-VE-N_JMD_-mCitrine-IRES-Puro encoded VE-cadherin (AA1-AA622) - N-cadherin (AA747-AA799) -VE-cadherin(AA675-AA784)-mCitrine. Thus, the membrane-proximal juxtamembrane region of VE-cadherin was replaced by the corresponding N-cadherin sequence. The N-cadherin(AA747-AA799) fragment was synthesized as a gBlock (Integrated DNA Technologies), and the flanking VE-cadherin fragments were PCR-amplified from pLV-VE-cadherin-mCitrine-IRES-puro before Gibson assembly into the EcoRI and NotI-digested pLV-VE-cadherin-mCitrine-IRES-puro backbone.

pLV-VE-N_JMD_-mMaple-IRES-puro was generated by replacing mCitrine (AgeI/NotI) in pLV-VE-N_JMD_-mCitrine-IRES-puro with mMaple, PCR-amplified from pUC-mMaple-Kan and using Gibson assembly.

pLV-N-VE_JMD_-mCitrine-IRES-Puro encoded N-cadherin (AA1-AA746) - VE-cadherin (AA623–AA674) - N-cadherin(800-906)-mCitrine. In this reciprocal chimera, the N-cadherin juxtamembrane region was replaced by the corresponding VE-cadherin sequence. The VE-cadherin(AA623-AA674) fragment was synthesized as a gBlock (Integrated DNA Technologies), and the flanking N-cadherin fragments were PCR-amplified from pLV-N-cadherin-mCitrine-IRES-puro before Gibson assembly into the EcoRI and NotI-digested pLV-VE-cadherin-mCitrine-IRES-puro backbone.

pLV-VE_ex_-N_in_-mCitrine-IRES-Puro encoded VE-cadherin (AA1-AA620) - N-cadherin (AA746-AA906)-mCitrine, comprising the VE-cadherin N-terminal extracellular and transmembrane regions fused to the complete N-cadherin cytoplasmic region. VE-cadherin(1-620) was amplified from pLV-VE-cadherin-mCitrine-IRES-puro and N-cadherin(AA746-AA906) from pLV-N-cadherin-mCitrine-IRES-puro, followed by Gibson assembly into the EcoRI and NotI-digested pLV-VE-cadherin-mCitrine-IRES-puro backbone.

pLV-VE_in_-N_ex_-mCitrine-IRES-Puro encoded N-cadherin (AA1-AA745) - VE-cadherin (AA621-AA784)-mCitrine, comprising the N-cadherin N-terminal extracellular and transmembrane regions fused to the complete VE-cadherin cytoplasmic region. N-cadherin(AA1-AA745) was amplified from pLV-N-cadherin-mCitrine-IRES-puro and VE-cadherin(AA621-AA784) from pLV-VE-cadherin-mCitrine-IRES-puro, followed by Gibson assembly into the EcoRI and NotI-digested pLV-VE-cadherin-mCitrine-IRES-puro backbone.

### Lentivirus production

Lentiviral particles were produced in HEK293FT cells following established protocols^23^. Briefly, confluent 10 cm dishes of HEK293FT cells were co-transfected with a total of 15 μg of the transfer vector encoding the gene of interest and 5 μg each of the third-generation packaging plasmids pMDLg/pRRE, pRSV-rev, and pCMV-VSVG. Transfections were performed using 50 μL of Lipofectamine 2000 (Thermo Fisher Scientific, #11668027) in a final volume of 10 mL Opti-MEM (Thermo Fisher Scientific, #31985070). At 48 hours post-transfection, viral supernatants were collected, passed through 0.22 μm filters (VWR, #CA28143-310), and concentrated using centrifugal filter units with a 100 kDa molecular weight cutoff (MilliporeSigma, #UFC910024). The concentrated viral preparations were aliquoted and either used immediately or stored at −80 °C for future use.

### Cell plating

Optical 96-well glass-bottom plates (Cellvis, P96-1.5H-N) were prepared by coating with bovine type I collagen at a concentration of 31 μg/mL in phosphate-buffered saline (PBS). The coating process was carried out at 37 °C for 2-4 hours. Cells were then seeded onto the coated plates at specified densities and cultured for predetermined durations before proceeding to fixation or live-cell imaging.

### Fixed and live-cell imaging

For live-cell imaging experiments, the culture medium was replaced with a low-autofluorescence, CO_2_-independent live-cell imaging solution (LIS) composed of 125 mM NaCl, 5 mM KCl, 1.5 mM MgCl_2_, 1.5 mM CaCl_2_, 10 mM D-glucose, and 20 mM HEPES buffer adjusted to pH 7.4. This solution was supplemented with 1% fetal bovine serum (FBS) and 5 ng/mL basic fibroblast growth factor (bFGF). To prevent evaporation and maintain environmental conditions during imaging, the plates were sealed with aluminium microplate seals (PolarSeal; Thomas Scientific, #1152A34). Cell fixation was performed by adding an equal volume of 4% formaldehyde in PBS directly to the existing culture medium or LIS, achieving a final formaldehyde concentration of 2%. The cells were incubated in this fixation solution for 15 min at room temperature. For immunofluorescence staining, cells were permeabilized and blocked by incubating them in ASBB solution - which consists of PBS with 10% FBS, 1% bovine serum albumin (BSA), 0.1% Triton X-100, and 0.01% NaN_3_ - for 30 minutes. Primary antibodies were diluted in ASBB and applied to the cells, followed by incubation either at room temperature for 2 h or at 4 °C overnight. After washing with PBS, secondary antibodies diluted 1:1000 in ASBB were added, and the cells were incubated at room temperature for 1 h. After washing with PBS, the fixed and stained cells were kept in PBS during imaging to maintain hydration and optical clarity.

Except for fluorescence-decay-after-photoconversion (FDAP) experiments, all fixed-cell and live-cell fluorescence imaging in this study was performed using a fully automated widefield fluorescence microscopy system built around a Nikon Ti2-E inverted microscope equipped with Nikon’s Perfect Focus System. Objectives utilized include a 4× 0.2 NA Plan Apo air objective, a 20× 0.75 NA Plan Apo air objective, a 40× 1.3 NA Plan Fluor oil immersion objective and a 60× 1.4 NA Plan Apo oil immersion objective (all from Nikon). Illumination was provided by a liquid light guide-coupled multispectral LED light source (SpectraX; Lumencor), allowing for excitation of multiple fluorophores. Image capture was facilitated by sCMOS camera (Orca Fusion-BT; Hamamatsu) to enable high-resolution and high-speed imaging. The entire setup was synchronized and controlled via a triggered device hub (NI-BB; Nikon) and enclosed within a custom-built environmental chamber (Digital Pixel) set to 37°C. Data acquisition and system control were managed using Nikon NIS-Elements Advanced Research (AR) software.

### Western blotting

Confluent 10cm dishes of Wild-type, N-cadherin-KO and VE-cadherin-KO HT-HUVEC were washed twice with PBS supplemented with Ca^2+^ and Mg^2+^ and lysed on ice for 5 min in ice-cold lysis buffer containing 1% (v/v) Triton X-100, 100 mM NaCl, 25 mM HEPES (pH 7.4) and 5 mM EDTA, supplemented with a complete protease inhibitor cocktail (one tablet per 50 ml). Lysates were collected by scraping, passed five times through a 25-gauge needle and centrifuged at 1,100 × g for 5 min to pellet nuclei and unbroken cells. The post-nuclear supernatants were collected for analysis. Aliquots containing 25 μg of protein were mixed with SDS sample buffer, heated at 95°C for 5 min and separated on 4-15% TGX polyacrylamide gels (BioRad; 4561084). Proteins were transferred to PVDF membranes using a semi-dry transfer system. Membranes were blocked for 1 h in 5% milk in PBS containing 0.1% Tween-20 (PBST), then incubated overnight at 4°C with primary antibodies against VE-cadherin (BD Transduction Laboratories, 610252; 1:400), N-cadherin (SinoBiological, 11039-R017; 1:100) and GAPDH (Thermo Fisher Scientific, MA5-15738; 1:1000), diluted in 2.5% milk in PBST. Following washing, membranes were incubated with the appropriate IRDye 800CW- or IRDye 680RD-conjugated secondary antibodies (LI-COR Biosciences; 1:1000 in PBST with 2.5% milk) for 1 h at room temperature. Membranes were washed, and fluorescence signals were acquired using a LI-COR Odyssey CLx imaging system. Band intensities were quantified using Image Studio 5. Cadherin band intensities were normalized to the corresponding GAPDH signal and then to the wild-type value within each independent experiment. Data were obtained from three independent experiments.

### Generation and validation of CRISPR-Cas9 knockout cells

HT-HUVEC knockout cells were generated by lentiviral transduction with LentiCRISPR v2 constructs encoding Cas9 and a single gene-specific sgRNA targeting CDH5, CDH2 or VASP. Puromycin selection was initiated 48 h after transduction and maintained thereafter during routine culture. For CDH5 knockout, the entire puromycin-resistant population was maintained as a polyclonal pool and used for subsequent experiments. For CDH2 and VASP knockout, single-cell clones were isolated from the puromycin-resistant populations by limiting dilution and expanded individually. Loss of VE-cadherin and N-cadherin expression in the CDH5- and CDH2-targeted cells, respectively, was validated by both immunoblotting and immunofluorescence. Loss of VASP expression in the selected VASP-targeted clone was validated by immunofluorescence. Knockout cells were generally generated using puromycin-resistant LentiCRISPR v2 constructs and selected with 0.5 µg/ml puromycin. A blasticidin-resistant version was used when puromycin resistance was required for subsequent expression constructs. Specifically, VASP-KO cells used for VE-cadherin-mCitrine imaging in Fig. 4j,k were generated using LentiCRISPR v2-Blast and selected with 10 µg/ml blasticidin. These cells were subsequently transduced with pLV-VE-cadherin-mCitrine-IRES-puro and selected with 0.5 µg/ml puromycin. N-cad-KO cells used for cell-edge dynamics analysis were generated using the puromycin-resistant LentiCRISPR v2 construct, followed by transduction with a blasticidin-resistant mScarlet3-CAAX expression construct and selection with 10 µg/ml blasticidin. Following cell line establishment, the corresponding antibiotics were maintained during routine culture.

### Fluorescence decay after photoconversion

FDAP was used instead of fluorescence recovery after photobleaching (FRAP) because movement and reshaping of these dynamic junctions can bring unbleached junctional material into a fixed FRAP region of interest and generate apparent fluorescence recovery. By contrast, FDAP quantifies only the decay of the locally photoconverted red population, such that unconverted junctional material entering the region does not compromise the measurement. FDAP experiments were performed using a Nikon AX point-scanning confocal microscope built around a Nikon Ti2-E inverted stand equipped with Nikon’s Perfect Focus System. The microscope was equipped with 405-, 488-, 561- and 640-nm laser lines, two GaAsP detectors and a Nikon Plan Apo 60×/1.4 NA oil-immersion objective. The 405-, 488- and 561-nm laser lines were used for photoconversion and image acquisition. Samples were maintained at 37°C using an LSI stage-top incubator, and acquisition was controlled Nikon NIS-Elements Advanced Research (AR) software. To quantify the turnover rate of mMaple-tagged cadherins at cell-cell junctions, 15,000-20,000 cells were plated 24 hours before imaging on collagen-coated glass-bottom 96-well plates. One hour prior to imaging, the full growth medium was replaced with living cell imaging solution (LIS). Cell junction areas were identified in the GFP channel, and three regions of interest (ROIs) measuring 6 μm × 6 μm were selected for analysis. Images were simultaneously acquired in both the 488 nm and 561 nm channels, with the acquisition process divided into three phases: Phase 1 (Pre-activation): Seven frames were captured at 10-second intervals to establish a baseline. Phase 2 (Activation): The selected ROIs were photoconverted using a 405 nm laser at 2% power for 8 μs per pixel. Phase 3 (Post-activation): Images were acquired at 10-second intervals over 13.5 min to monitor fluorescence decay. For the control condition, the entire field of view was activated instead of specific ROIs, and only Phase 3 imaging was performed. This control was used to normalize for bleaching effects during imaging. Fluorescence intensity time courses for each cadherin were generated by using the ROIs during imaging and processed using Fiji plugins: “create spectrum jru v1” for time-course extraction, “combine all trajectories jru v1” for grouping spectra, and “normalize trajectories jru v1” for integral normalization to ensure comparability.

### AUC quantification

For each FDAP trace, we used the area under the curve (AUC) to quantify the retention of photoconverted cadherin fluorescence over the observation period without fitting a kinetic model. Previous studies have used AUC to summarize fluorescence recovery after photobleaching^61,62^. For each individual ROI/cell trace, the normalized signal values were integrated from 0 to 810 s. AUC was calculated using the trapezoidal rule on the normalized intensity versus time curve:

AUC = integral from 0 to 810 s of normalized signal(t) dt

Each individual trace contributed one AUC value and was treated as one independent data point for downstream plotting and statistical analysis. Higher AUC values indicate greater signal retention over the observation period, whereas lower AUC values indicate faster signal loss/turnover.

### G-LISA Assay

Intracellular levels of active GTP-bound Rac1 were quantified using the G-LISA Rac1 Activation Assay Biochem Kit (Cytoskeleton, Inc., BK125), strictly following the manufacturer’s instructions. Briefly, 15k cells were cultured in collagen-coated glass bottom 96 well plates for 24 hours to establish stable monolayers. Cells were washed with ice-cold PBS and rapidly lysed using the provided lysis buffer supplemented with a protease inhibitor cocktail. Lysates were clarified by centrifugation at 12,000 × g for 2 minutes at 4°C. Total protein concentrations were immediately determined using the Precision Red Advanced Protein Assay reagent included in the kit to ensure precise normalization. Equal amounts of total protein were loaded into the G-LISA 96-well plate coated with the Rac-GTP-binding domain (PBD) of p21-activated kinase (PAK). The plate was incubated at 4°C for 30 minutes with vigorous shaking. After washing, captured Rac1-GTP was detected using a specific anti-Rac1 primary antibody (1:500), followed by a horseradish peroxidase (HRP)-conjugated secondary antibody. The signal was developed using the HRP detection reagent, and absorbance was measured at 490 nm using a microplate reader. Relative Rac1 activity was calculated by normalizing the absorbance values to those of controls.

### qPCR

Total RNA was isolated from HT-HUVEC using the GenCatch Total RNA Extraction Miniprep Kit (Epoch Biolabs; Cedarlane Labs, 1660050) according to the manufacturer’s instructions. An on-column DNase digestion was performed during RNA purification using DNase I and Buffer RDD (Qiagen, 79254) for 15 min at room temperature to remove residual genomic DNA. RNA concentration was measured using a DS-11 FX+ spectrophotometer/fluorometer (DeNovix) . For each sample, 1 μg of total RNA was reverse transcribed in a 20-μL reaction using RevertAid Reverse Transcriptase, oligo(dT)18 primers and RiboLock RNase Inhibitor (Thermo Scientific, FEREO0381). Reverse transcription was performed at 42 °C for 60 min followed by 70 °C for 10 min. The resulting cDNA was diluted 1:20 before quantitative PCR. Quantitative PCR was performed using iTaq Universal SYBR (Bio-Rad, 1725121) on a CFX96 Real-Time PCR Detection System (Bio-Rad). Each 10-μL reaction contained 5 μL SYBR, 0.25 μL each of 10 μM forward and reverse primers, 0.25 μL diluted cDNA and nuclease-free water. The specific primer sequences used, written in the 5′-3′ direction, were as follows:

*CDH5*

Forward: TTGGAACCAGATGCACATTGAT Reverse: TCTTGCGACTCACGCTTGAC

*CDH2*

Forward: TCAGGCGTCTGTAGAGGCTT Reverse: ATGCACATCCTTCGATAAGACTG

*GAPDH*

Forward: CTGGGCTACACTGAGCACC

Reverse: AAGTGGTCGTTGAGGGCAATG

Relative gene expression levels were normalized to the internal control *GAPDH* and calculated using the comparative cycle threshold method 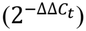. All reactions were performed in triplicate.

### Permeability assay

Endothelial monolayer permeability was assessed using a FITC-dextran Transwell assay adapted from Seetharaman et al. (2026)^30^. HT-HUVEC were seeded onto 0.4-μm-pore 12-well Transwell inserts (Corning, VWR #734-1579) and cultured for 24-48 h to establish confluent monolayers. The apical and basolateral compartments contained 200 μl and 1.5 ml of culture medium, respectively. At the start of the assay, the apical medium was replaced with 200 µl of fresh culture medium containing 4-kDa FITC-dextran (Sigma-Aldrich, FD4-100MG) at a final concentration of 1 mg/ml, prepared by diluting a 100 mg/ml stock solution 1:100 in sterile water. The basolateral medium was replaced with fresh medium without tracer. Cells were incubated for 2 h at 37 °C and 5% CO_2_. Following incubation, 200 μl of medium was collected from the basolateral compartment and transferred to a 0.5 mL transparent thin-wall tube. FITC fluorescence was measured directly using a DS-11 FX+ spectrophotometer/fluorometer (DeNovix) using the blue fluorescence channel. Basolateral FITC fluorescence was used as a measure of dextran passage across the endothelial monolayer and was normalized to the corresponding control condition.

### Image Analysis

#### Quantification of cell edge dynamics

To systematically profile membrane protrusion and retraction kinetics, we utilized a computational framework previously used by our group^29^. Wild-type, N-cadherin-overexpressing and N-cad-KO HT-HUVEC stably expressing the plasma membrane marker mScarlet3-CAAX were imaged using time-lapse microscopy. Cell masks were generated from the mScarlet3-CAAX signal, and the perimeter of each segmented cell was divided into 180 equally spaced coordinate windows. For each window, edge velocity was calculated from the component of frame-to-frame displacement normal to the local cell edge. Groups of five adjacent windows were subsequently averaged to generate 180 peripheral coordinate windows, from which two-dimensional spatiotemporal edge-velocity maps were constructed. Protrusive and retractive events were identified from these maps using the following thresholds: protrusions were defined as connected regions exceeding 25 pixels with edge velocities > 0.5 μm/min and retractions as connected regions exceeding 25 pixels with edge velocities < -0.5 μm/min. Using protrusion and retraction events detected this way, mean edge velocity, duration, and event frequency were quantified and reported as per-cell averages.

#### Junction morphology analysis

Junction morphology was quantified from fixed-cell fluorescence images of HT-HUVEC expressing the indicated mCitrine-tagged cadherin constructs. Images were acquired on the Nikon Ti2-E widefield imaging system described above using a 60× 1.4NA oil-immersion objective. For each image, 200 × 200-pixel regions containing cell-cell junctions were manually selected at random for analysis. Junctional regions were segmented in Ilastik (version 1.4.1)^63^ using a pixel-classification model trained to distinguish junctional signal from background; the same trained classifier was applied to all experimental conditions. Binary junction masks were subsequently analysed using custom Python scripts based on scikit-image. Eight-connected foreground objects with an area smaller than 20 pixels were removed from each binary mask before analysis. The filtered masks were skeletonized with skimage.morphology.skeletonize to obtain one-pixel-wide centrelines. For each region of interest, mean skeleton-component length was estimated by dividing the total number of skeleton pixels by the number of 8-connected skeleton components. To estimate junction width, the medial axis and Euclidean distance transform of each filtered mask were obtained with skimage.morphology.medial_axis (return_distance=True). At each medial-axis pixel, local width was estimated as twice the distance to the nearest background pixel. Local widths were averaged across the medial-axis pixels in each region. Mean component length and mean junction width were converted from pixels to micrometres using the calibrated pixel size for each dataset. Junction length and width measurements were used to compare the morphology of the different cadherin constructs. Sample numbers and independent replicate information are provided in the corresponding figure legends.

#### Analysis of junctional dynamics

Junctional dynamics were quantified from time-lapse fluorescence images of HT-HUVEC monolayers stably expressing VE-cadherin-mCitrine or N-cadherin-mRuby3. Images were acquired using a 60× 1.4 NA oil-immersion objective at 30-s intervals for 34 min on the widefield imaging system described above. Junctional regions were segmented using the pixel-classification workflow in Ilastik as described above to generate binary masks at each time point. Frame-to-frame junctional persistence was quantified using the Jaccard similarity index between masks at consecutive time points, A_t_ and A_t+Δt_:

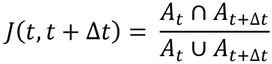

Under this metric, a Jaccard index of 1 denotes a perfectly static junction, whereas lower values indicate increased junctional remodelling and displacement.

#### Collective cell migration analysis

Collective migration assays were performed and analysed following previously established protocols ^23^. Briefly, confluent HT-HUVEC monolayers were labelled with Hoechst 33342 (1:10000 in full medium) and imaged on the Nikon Ti2-E widefield system described above using a 4× objective. Time-lapse images were acquired at 10 min intervals for 4 h. Cell nuclei were automatically segmented and tracked over time, and single-cell migration speeds were calculated from nuclear displacements between consecutive frames and averaged over 10 time points. Collective coordination was quantified from the pairwise correlation of cell velocity vectors between each tracked cell and neighbouring cells within a 100-μm radius. Migration speed and coordination were compared between the indicated cadherin knockout, overexpression and domain-swap conditions.

#### Quantification of junctional resistance

To assess the mechanical integrity of the endothelial barrier under acute stress, HT-HUVEC monolayers expressing mCitrine-tagged cadherin constructs were imaged before and after thrombin treatment (1 U/ml). Cadherin-associated mCitrine fluorescence was used to distinguish cell-covered regions from cell-free gaps. Images acquired before thrombin addition and at the experimental end point were processed using a pixel-classification workflow in Ilastik to generate binary segmentation masks of cell-covered and cell-free regions. For each image, cell area percentage was calculated as the segmented cell-covered area divided by the total field of view:

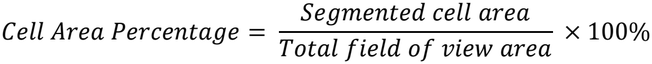

Loss of monolayer coverage was calculated as the difference in cell area percentage between the pre-treatment baseline and the post-thrombin end point for each biological replicate.

#### Line scan profiling

Fluorescence intensity profiles for cadherins were generated using the “Plot Profile” tool in FIJI. The resulting intensity values were exported and re-plotted using GraphPad Prism software. For the analysis of junctional actin organization in Fig. 4i, cell-cell interfaces were identified manually from the continuous cortical phalloidin signal separating adjacent cells. This cortical F-actin signal remained detectable in both wild-type and VASP-KO monolayers. Junctions were selected independently of whether a local actin punctum was present, and line scans were drawn across the identified interfaces. Phalloidin intensity profiles were extracted using the Plot Profile tool in FIJI and re-plotted in GraphPad Prism.

#### Quantitative immunofluorescence analysis of pMLC

Paired fluorescence images of phalloidin-stained F-actin and phosphorylated myosin light chain (pMLC) were analysed in wild-type, VE-cad-KO and N-cad-KO HT-HUVEC (Fig. 6f,g). For each field of view, a custom Python script applied Gaussian smoothing and local intensity thresholding to the phalloidin image to generate a binary F-actin mask. The mask was refined by morphological opening and removal of small objects, then applied to the corresponding pMLC image. Mean background fluorescence in the pMLC channel was subtracted from the mean pMLC intensity within the mask, yielding one background-corrected value per field of view (Fig. 6g).

### Proximity labelling (miniTurbo)

N-cad-KO HT-HUVEC expressing VE-cadherin-miniTurbo and VE-cad-KO HT-HUVEC expressing N-cadherin-miniTurbo were grown to approximately 90% confluence in 15cm dishes. Each biological replicate comprised cells from two dishes, and three biological replicates were independently cultured, labelled and harvested for each condition. For proximity labelling, the culture medium was replaced with medium containing biotin at a final concentration of 40 µM, and cells were incubated for 1 h before harvesting. Each dish was washed twice with 10 ml of ice-cold PBS, and cells were collected by scraping in ice-cold PBS. Cell suspensions were centrifuged at 500 × g for 5 min, and the supernatants were removed. Cell pellets were weighed, flash-frozen on dry ice and stored at −80 °C until processing. Streptavidin affinity purification was carried out essentially as described in^64^. Briefly, cells were lysed at 4°C in a 1:10 (pellet weight/lysis buffer) volume of modified RIPA (modRIPA) (50 mM Tris-HCl, pH 7.4, 150 mM NaCl, 1 mM EDTA, 1 mM MgCl2, 1% NP40, 0.1% SDS, 0.4% sodium deoxycholate, 1 mM PMSF, and 1x Protease Inhibitor cocktail (Sigma-Aldrich, 4422) buffer prior to sonication (15 s (three cycles of 5 s on and 3 s off) at 30% amplitude (QSonica Q125 1/8 inch 120 V probe sonicator)) and incubation with 1:1000 volumes of TurboNuclease (BioVision Inc., 9207) and RNase A (Bio Basic, RB0473) at 4°C for 15 min. Next, the SDS concentration was increased to 0.5% (by the addition of 10% SDS) and the samples were rotated at 4°C for a further 5 min. Samples were centrifuged at 15,000 × g for 15 min and equal volumes of the supernatants were used for biotinylated protein capture using 15 µl bead-volume of pre-washed (with modRIPA) streptavidin agarose beads (GE Healthcare Life Science, 17511301). After 3 h, the beads were transferred to a new 1.5 ml tube and washed once with SDS-Wash buffer (25 mM Tris-HCl, pH 7.4, 2% SDS), twice with RIPA buffer (50 mM Tris-HCl, pH 7.4, 150 mM NaCl, 1 mM EDTA, 1% NP40, 0.1% SDS, 0.4% sodium deoxycholate), once with TNNE buffer (25 mM Tris-HCl, pH 7.4, 150 mM NaCl, 1 mM EDTA, 0.1% NP40), and three times with 50 mM ammonium bicarbonate (ABC buffer), pH 8.0. On-bead digestion was performed with 1 µg of trypsin (ProMega, V511A) in 60 µl of ammonium bicarbonate (ABC) buffer (50 mM ABC in HPLC-grade water), shaking overnight at 37°C, followed by further digestion with an additional 0.5 µg of trypsin for 3 h. Peptide supernatants were collected into a new tube and beads were washed twice with HPLC-grade water and this supernatant was pooled with the peptide supernatant and subsequently dried using vacuum centrifugation. Peptides were stored at -80°C until ready for mass spectrometry analysis.

### Mass spectrometry analysis

Peptides were reconstituted in 20 µL of 5% formic acid (in HPLC-grade water) for loading onto EvoTip Pure tips (EvoSep) according to the manufacturer’s specifications, then stored in 0.1% formic acid until analysis. Samples were analysed by an EvoSep One (EvoSep) LC system using a 60 sample per day (SPD) gradient. Mobile phases were the EvoSep standard, consisting of 0.1% formic acid in water and 0.1% formic acid in ACN. Separation was performed on an EvoSep EV1109 Performance column (8 cm × 150 µm, 1.5 µm C18 packing). The column was coupled to a Bruker timsTOF Pro 2 (Bruker) via a 20 µm silica emitter (Bruker CaptiveSpray ZDV Sprayer 20) and held at 40°C in a Bruker Column Toaster.

MS data were collected on the timsTOF Pro 2 using DDA-parallel accumulation-serial fragmentation (PASEF)^65,66^ mode. The CaptiveSpray source was set to a capillary voltage of 1600 V, a 3.0 l/min dry gas flow rate, and a temperature of 180°C. MS/MS triggering was performed using a standard 10-frame PASEF cycle with a cycle overlap of 4 and a total cycle time of 1.16 s over the whole ion mobility range (0.6-1.6 1/K0). Active exclusion was enabled with a 0.4 min release delay, and precursor repetitions were enabled with a minimum target intensity of 17,500 arbitrary units and an intensity threshold of 1750 arbitrary units, and/or where MS precursor intensity was four times greater than initially recorded. Default isolation widths were used. Singly charged precursor ions were excluded by a polygonal filter in timsControl 4 (Bruker). Precursor mobility was used to determine the collision energy for fragmentation, ranging from 17.12 eV at 0.6 1/K0 to 76.46 eV at 1.6 1/K0.

Bruker timsTOF files were not converted from their default .d format. For spectral count-based DDA analysis, files were searched using MSFragger 3.5^67^ via the FragPipe computational platform (version 20.0). Files were searched against a human protein database from UniProt (downloaded June 28, 2023) containing only reviewed sequences and supplemented with contaminants and PDB-specific proteins^68^ and reversed sequences acting as decoys. The peptide database was produced in silico to mimic trypsin (cleavage at K and R residues with no cuts before P), allowing up to two missed cleavages. The database was populated with peptides of 7-50 residues in length and 500-5000 Da in mass. No fixed modifications were selected, and methionine oxidation and protein N-terminal acetylation were allowed as variable modifications. The precursor and fragment mass tolerances were set to ±20 ppm. Other search parameters used the default settings. Peptide validation was performed via the ProteinProphet and PeptideProphet applications of Philosopher^69,70^ 5.0.0 in FragPipe. PeptideProphet was run with the following default closed-search parameters: “-decoyprobs -ppm -accmass -nonparam -expectscore” (and Percolator with min probability 0.5 and settings “-only-psms -no-terminate -post-processing-tdc”), and ProteinProphet was run with “-maxppmdiff 2000000”.

DDA intensity was calculated using the IonQuant^71^ package from the same version of FragPipe and the same MSFragger settings. Cross-run normalization was turned off and only top-N intensity was calculated from all available ions.

To identify proteins preferentially enriched in the VE-cadherin or N-cadherin proximity datasets, we compared bait-normalized protein intensities between the two conditions using both the magnitude of the between-condition difference and its consistency across three biological replicates. Proteins with zero intensity in all six samples were excluded before zero-value replacement and statistical analysis. The BIRA_MINI reference entry used for normalization was also excluded from candidate testing. For the remaining proteins, individual zero-intensity values were replaced with 0.0001 before normalization. Sensitivity analysis confirmed that the direction of cadherin preference and candidate classifications were robust to the alternative zero-replacement values evaluated in Supplementary Table 4. For each sample, protein intensities were divided by the intensity of the BIRA_MINI reference entry (sp|X06700|BIRA_MINI) in the same sample. Mean normalized intensities were calculated across the three biological replicates in each condition. Log_2_ fold changes were calculated as log_2_(VE-cadherin/N-cadherin), such that positive values indicate VE-cadherin bias and negative values indicate N-cadherin bias. Statistical comparisons were performed using two-sided unpaired Welch’s t-tests on log_2_-transformed normalized intensities. Proteins with an p-value < 0.05 and an absolute log_2_ fold change > 1 were classified as cadherin-biased candidates. Candidates were ranked by fold enrichment within each cadherin-biased group, and the 50 most enriched candidates in each direction were selected for network visualization.

### Statistical analysis

Statistical analyses were performed using GraphPad Prism or using custom Python code. Statistical tests were selected according to the experimental design and comparison structure. For comparisons between two groups, paired two-tailed Student’s t-tests were used for matched measurements, whereas unpaired two-tailed Student’s t-tests were used for independent groups. Welch’s t-tests were used for specified independent comparisons in which equal variance was not assumed, including the proximity-proteomics and cell-edge-dynamics analyses. For experiments involving three or more groups, one-way analysis of variance (ANOVA) was used. Dunnett’s multiple-comparisons test was applied when each experimental condition was compared only with a single reference group, typically wild type or control, whereas Tukey’s multiple-comparisons test was used when all pairwise comparisons among groups were evaluated. Parametric tests were used for continuous quantitative measurements; data distributions were inspected for gross deviations from normality and extreme outliers, but formal normality testing was not used as a prerequisite because several experiments contained small numbers of independent biological replicates. For the proximity-proteomics analysis, two-sided unpaired Welch’s t-tests were performed on log_2_-transformed bait-normalized protein intensities as described in the Mass spectrometry analysis section. The statistical unit, sample size, number of independent experiments, exact statistical test and multiple-comparisons procedure are specified in the corresponding figure legends. P values < 0.05, or adjusted P values < 0.05 where multiple-testing correction was applied, were considered statistically significant.

### Use of artificial intelligence

ChatGPT (OpenAI) and Claude (Anthropic) were used during manuscript preparation to assist with language editing, including improvements to grammar, clarity, wording and writing style of author-generated text. All AI-assisted edits were reviewed and revised by the authors, who take full responsibility for the accuracy and content of the final manuscript.

### Code and data availability

Data and code are available from the authors upon reasonable request.

## ACKNOWLEDGEMENTS

We thank Dr. Rodrigo Reyes and Dr. Feng Zhang for sharing plasmids; Dr. Abigail Gerhold for access to their confocal microscopy system used for the FDAP experiments; Xiao Tan for technical assistance, including reagent preparation and support with laboratory maintenance; and members of our laboratories for helpful discussions. We thank the Network Biology Collaborative Centre Proteomics Facility (NBCC; RRID: SCR_025375) at the Lunenfeld-Tanenbaum Research Institute for proteomics support.

## SUPPLEMENTARY VIDEO LEGENDS

**Supplementary Video 1** | **Differential junctional dynamics of VE-cadherin and N-cadherin in endothelial cells**. Representative time-lapse fluorescence imaging of a mosaic HT-HUVEC monolayer composed of cells expressing VE-cadherin-mCitrine (green) or N-cadherin-mRuby3 (magenta), corresponding to Fig. 2c. Nuclei are labelled with Hoechst (blue). Under basal conditions, VE-cadherin-positive junctional structures show greater morphological persistence, whereas N-cadherin-positive junctions undergo more extensive remodelling over time. Images were acquired every 30 s for 34 min. Time is shown as hh:mm:ss. Images are displayed at 10 frames s^−1^. Scale bar, 20 μm.

**Supplementary Video 2** | **Differential retention of N-cadherin-mMaple and VE-cadherin-mMaple following photoconversion**. Representative fluorescence decay after photoconversion (FDAP) sequences corresponding to Fig. 2e show the green and photoconverted red states of N-cadherin-mMaple (top) and VE-cadherin-mMaple (bottom) at HT-HUVEC cell-cell junctions. Junctional regions were locally photoconverted using 405-nm illumination, and red-state fluorescence was followed at 10-s intervals. Yellow boxes indicate the photoconversion sites. Time is shown as hh:mm:ss. Images are displayed at 10 frames s^−1^. Scale bars, 5 µm.

**Supplementary Video 3** | **Differential disruption of N-cadherin- and VE-cadherin-expressing endothelial monolayers following thrombin treatment**. Representative time-lapse sequences corresponding to Fig. 2h show HT-HUVEC monolayers expressing N-cadherin-mCitrine (left) or VE-cadherin-mCitrine (right) before and after synchronized addition of thrombin (1 U ml^−1^). Images were acquired every 30 s for 58:30 min. N-cadherin-mCitrine monolayers show greater loss of cell-covered area, whereas VE-cadherin-mCitrine monolayers retain greater coverage. Time is shown as mm:ss, relative to thrombin addition. Images are displayed at 24 frames s^−1^. Scale bars, 100 µm.

**Supplementary Video 4** | **VE-cadherin loss redistributes VASP in living endothelial cells**. Time-lapse live imaging of mRuby3-VASP in wild-type (left) and VE-cad-KO (right) HT-HUVEC. In wild-type cells, VASP showed enrichment at cell-cell junctions, whereas loss of VE-cadherin reduced junctional VASP accumulation and redistributed VASP away from junctional structures. Images were acquired every 30 s for 59.5 min. Images are displayed at 24 frames s^−1^. Time is shown as hh:mm:ss. Scale bars, 50 µm.

**Supplementary Video 5** | **VASP supports endothelial monolayer integrity during thrombin challenge**. Time-lapse imaging of VE-cadherin-mCitrine in control (left) and VASP-KO (right) HT-HUVEC monolayers during a thrombin challenge. VASP-KO monolayers showed greater junctional disruption and loss of cell-covered area than control monolayers after thrombin addition. Images were acquired every 30 s for 59.5 min. Images are displayed at 24 frames s^−1^. Time is shown as mm:ss, relative to thrombin addition. Scale bars, 100 µm.

**Supplementary Video 6** | **Thrombin treatment preferentially increases junctional N-cadherin accumulation**. Time-lapse imaging of N-cadherin-mMaple (left) and VE-cadherin-mMaple (right) in living HT-HUVEC during stimulation with thrombin (0.1 U/ml). Thrombin addition increased N-cadherin fluorescence at endothelial cell-cell junctions, whereas VE-cadherin did not show a comparable increase under the same condition. Images were acquired every 30 s for 28.5 min. Images are displayed at 10 frames s^−1^. Time is shown as mm:ss, relative to thrombin addition. Scale bars, 50 µm.

