## Extended Data Figures 1-4 for "VE-cadherin and N-cadherin partition stability and plasticity at endothelial cell-cell junctions"

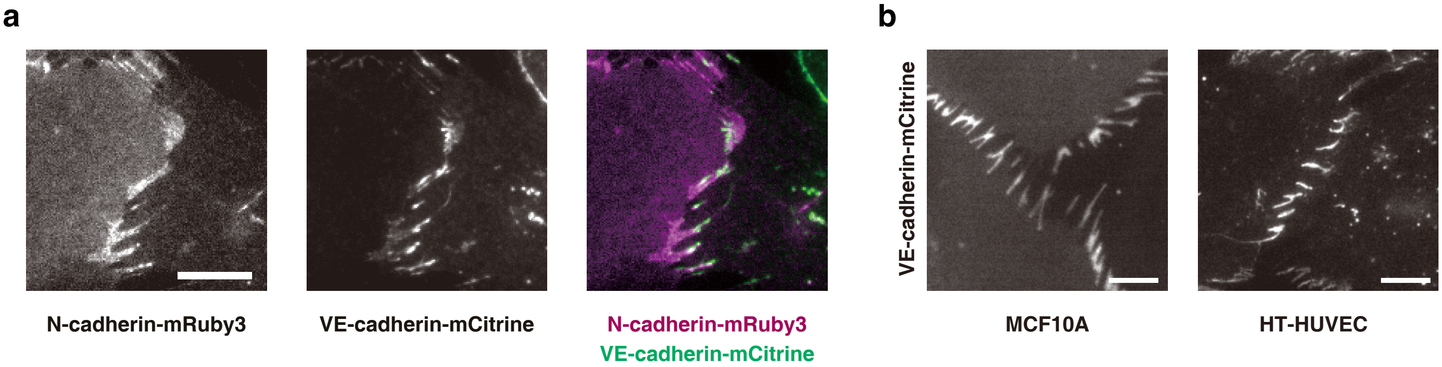


**Extended Data Fig. 1. Fluorescent cadherin reporters recapitulate distinct junctional organization, and VE-cadherin induces finger-like contacts in epithelial cells**

**a,** Representative fluorescence images of HT-HUVEC co-expressing N-cadherin-mRuby3 (magenta) and VE-cadherin-mCitrine (green). The merged image shows partial segregation of the two cadherins, with VE-cadherin concentrated at the tips of cadherin fingers while N-cadherin is more broadly distributed along the junction. **b,** Comparison of junction morphology upon expression of VE-cadherin-mCitrine in epithelial MCF10A cells (left), which do not endogenously express VE-cadherin, and in endothelial HT-HUVEC (right). The introduction of VE-cadherin into MCF10A cells results in the formation of characteristic finger-like junctions. Scale bars, 5 μm.

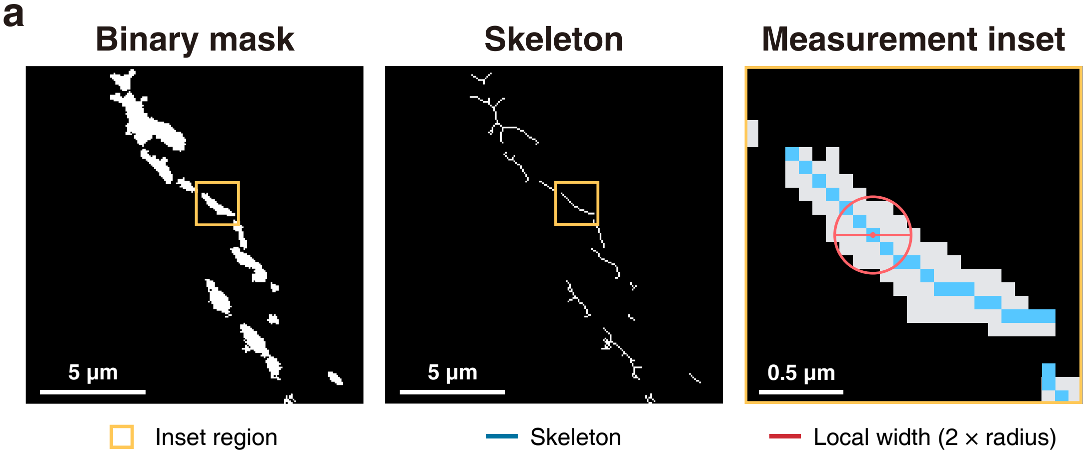


**Extended Data Fig. 2. Workflow for junction morphology quantification**

**a,** Junctional fluorescence was segmented to generate a binary mask (left), which was then skeletonized to obtain one-pixel-wide centrelines (middle). Yellow boxes mark the region enlarged at right, where the skeleton (cyan) is overlaid on the mask. Gaps between disconnected components are preserved. For each image, mean skeleton-component length was estimated by dividing the total number of skeleton pixels by the number of 8-connected components. Local junction width was estimated as twice the Euclidean distance from each medial-axis pixel in the mask to the nearest background pixel. The red circle and its diameter illustrate one local-width measurement. Widths were averaged across medial-axis pixels. Mean skeleton-component length and mean junction width were converted to micrometres for the analysis in Fig. 3c. Scale bars, 5 µm (left and middle) and 0.5 µm (right).

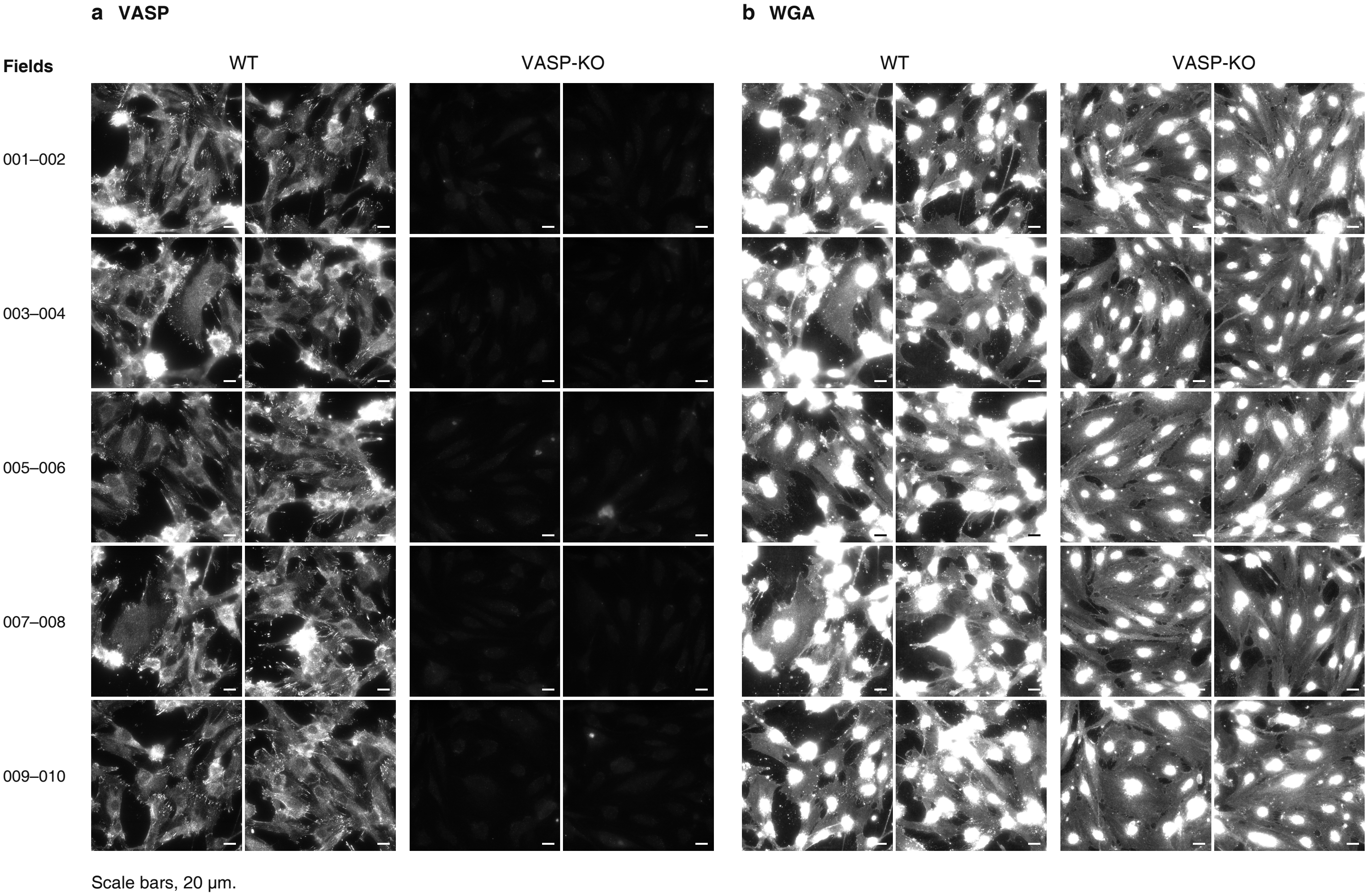


**Extended Data Fig. 3. Immunofluorescence validation of VASP knockout in HT-HUVEC.**
**a,** VASP immunofluorescence in wild-type (WT) and VASP-KO HT-HUVEC. **b,** Wheat germ agglutinin (WGA) staining of the corresponding fields. Ten fields (001-010) are shown for each genotype. Scale bars, 20 µm.

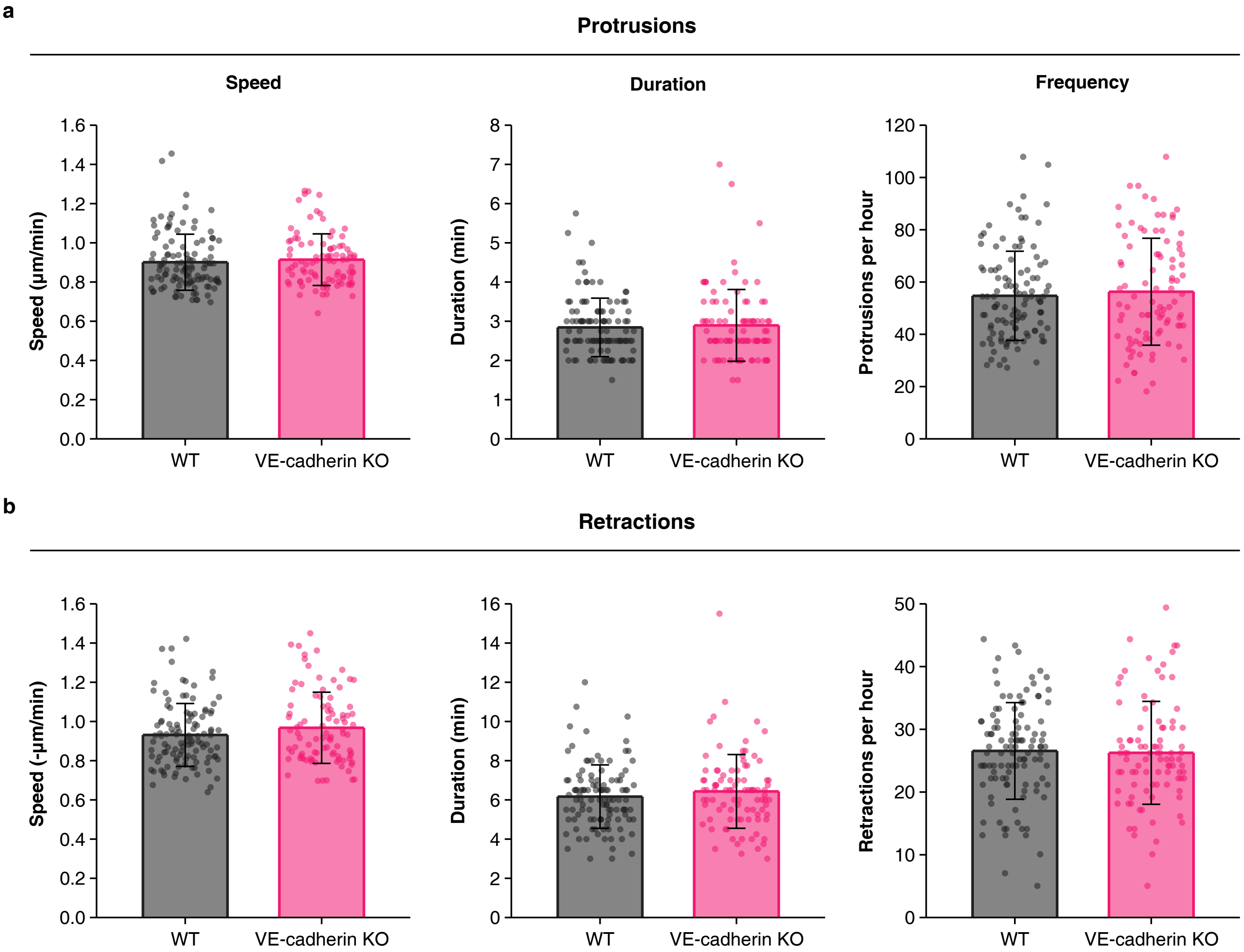


**Extended Data Fig. 4. VE-cadherin loss does not detectably alter cell-edge dynamics in isolated endothelial cells.**
**a, b,** Quantification of cell-edge protrusion and retraction dynamics in isolated wild-type (WT) and VE-cadherin-KO HT-HUVEC expressing the plasma-membrane marker mScarlet3-CAAX. Protrusion speed, duration and frequency are shown in panel a, and retraction speed, duration and frequency are shown in panel b. These parameters were quantified using the same edge-dynamics analysis workflow as in Fig. 5. Loss of VE-cadherin did not significantly alter any of the measured protrusion or retraction parameters relative to WT cells. Data are presented as mean ± s.d. from individual cells pooled from three independent biological experiments (WT, 111 cells; VE-cadherin-KO, 96 cells). Statistical comparisons were performed using two-sided Welch’s t-tests. All comparisons were not significant ($P > 0.05$).
